# WNK1 Stabilizes B Cell Signaling Thresholds by Coupling Ion Homeostasis to Antigen Receptor and Chemokine Networks

**DOI:** 10.64898/2026.12.03.771171

**Authors:** Il-Young Hwang, Chung Park, Kishore Kanakabandi, Stacy Ricklefs, Paul Gardina, Craig Martens, John H. Kehrl

## Abstract

B cell development and humoral immunity require tight control of antigen receptor signaling thresholds, yet how these thresholds are stabilized remains unclear. Here we identify the serine/threonine kinase WNK1 as a central regulator of signaling fidelity in B cells. Conditional deletion of Wnk1 in the B cell lineage caused a developmental collapse at the early pro-B to late pro-B/pre-B transition resulting in near-complete loss of peripheral B cells. Despite this, low levels of IgM and IgA persisted, whereas IgG subclasses were profoundly reduced, consistent with a disproportionate impairment of class-switched humoral responses. Transcriptomic analysis revealed that WNK inhibition induces a coordinated rewiring of signaling and metabolic programs, modifies the transcriptional response to CXCL13, and partially overlaps with hyperosmotic stress. These findings show that WNK1 links ion homeostasis to antigen and chemokine receptor signaling to maintain signaling stability and identify ionic homeostasis as a key determinant of B cell development.

## Introduction

B cell development in the bone marrow is governed by a network of signaling pathways that integrate cues from cytokine receptors, chemokine receptors, and the pre–B cell receptor (pre-BCR) to coordinate proliferation, survival, and differentiation[1–8]. Interleukin-7 receptor (IL-7R) signaling is essential at early stages to promote survival and cell cycle progression of pro- and large pre-B cells. As cells transition through the pre-BCR checkpoint, signaling through SYK, BLNK, and BTK drives activation of PLCγ2, calcium flux, and MAPK pathways facilitating allelic exclusion and differentiation. In parallel, chemokine signaling through CXCR4 regulates positioning within bone marrow niches by engaging G protein dependent pathways. The integration of these pathways ensures orderly developmental progression, while disruption leads to impaired selection and developmental arrest.

Following their exit from the bone marrow, immature B cells migrate to the spleen, where they complete maturation through transitional stages that are tightly regulated by survival and selection signals[2, 9–14]. Transitional type 1 (T1) B cells are highly sensitive to negative selection, whereas progression to the transitional type 2 (T2) stage permits acquisition of pro-survival signals including tonic B cell receptor (BCR) signaling and BAFF receptor engagement. These cues drive differentiation into mature follicular (FO) or marginal zone (MZ) B cells. This is influenced by BCR signal strength, Notch2 activation, and splenic microenvironmental inputs, which together establish a functional and self-tolerant peripheral B cell repertoire.

The generation of effective humoral immunity further requires dynamic coordination of antigen receptor signaling, costimulatory pathways, cytokine cues, and chemokine-directed migration[15–19]. Chemokine receptors such as CXCR4, CCR7, and CXCR5 direct positioning within bone marrow niches, follicles, and germinal centers, thereby controlling access to antigen and T cell help. These processes are tightly coupled as migration shapes antigen encounter, while antigen receptor signaling feeds back to regulate chemokine responsiveness and adhesion, thereby linking spatial organization to signaling output.

The intracellular mechanisms that couple receptor signaling to the biophysical state of the cell including ionic composition, volume, membrane tension, and cytoskeletal mechanics remain incompletely defined[20, 21]. With-no-lysine (K) kinase 1 (WNK1) is a serine/threonine kinase best known for regulating ion transport and cell volume through activation of OSR1 (encoded by *OXSR1*) and STK39 and downstream cation/chloride cotransporters[22–26]. WNK1 influences cytoskeletal organization, vesicular trafficking, and cell cycle progression. In lymphocytes, WNK1 has been implicated in chemokine-driven migration, integrin-mediated adhesion, and receptor-induced proliferation suggesting that it may link ion homeostasis to immune receptor signaling and thereby stabilize signaling thresholds during developmental and activation checkpoints[27–31].

To define the B cell intrinsic role of WNK1 in vivo, we generated mice with conditional deletion of WNK1 in the B cell lineage using mb1-Cre[32], which initiates recombination at early developmental stages. We find that WNK1 is required for efficient B cell development, the maintenance of peripheral B cell compartments, and robust class-switched antibody responses. By integrating developmental phenotyping with transcriptional analyses comparing WNK inhibition and hypertonic stress, we provide evidence that WNK1 regulates immune signaling architecture through mechanisms that are distinct from canonical osmotic stress responses.

## Results

### WNK1 signaling model and component expression during B cell development, maturation, and differentiation

Previous studies have demonstrated that WNK1 exhibits constitutive basal activity in many unstimulated cell types[24, 30, 33]. Basal phosphorylation of the downstream kinases OSR1 and SPAK is readily detectable in unstimulated cells and rapidly declines following WNK1 inhibition indicating continuous pathway activity. Because intracellular chloride concentrations in resting cells only partially suppress WNK1, the kinase remains partially active under steady-state conditions where it contributes to the regulation of ion homeostasis and cell volume. The loss of WNK1 is predicted to reduce basal OSR1/SPAK signaling, disrupt ion homeostasis and cell volume regulation, and impair cellular processes that depend on this tonic signaling pathway (**Figure 1A**).

**Figure 1.**
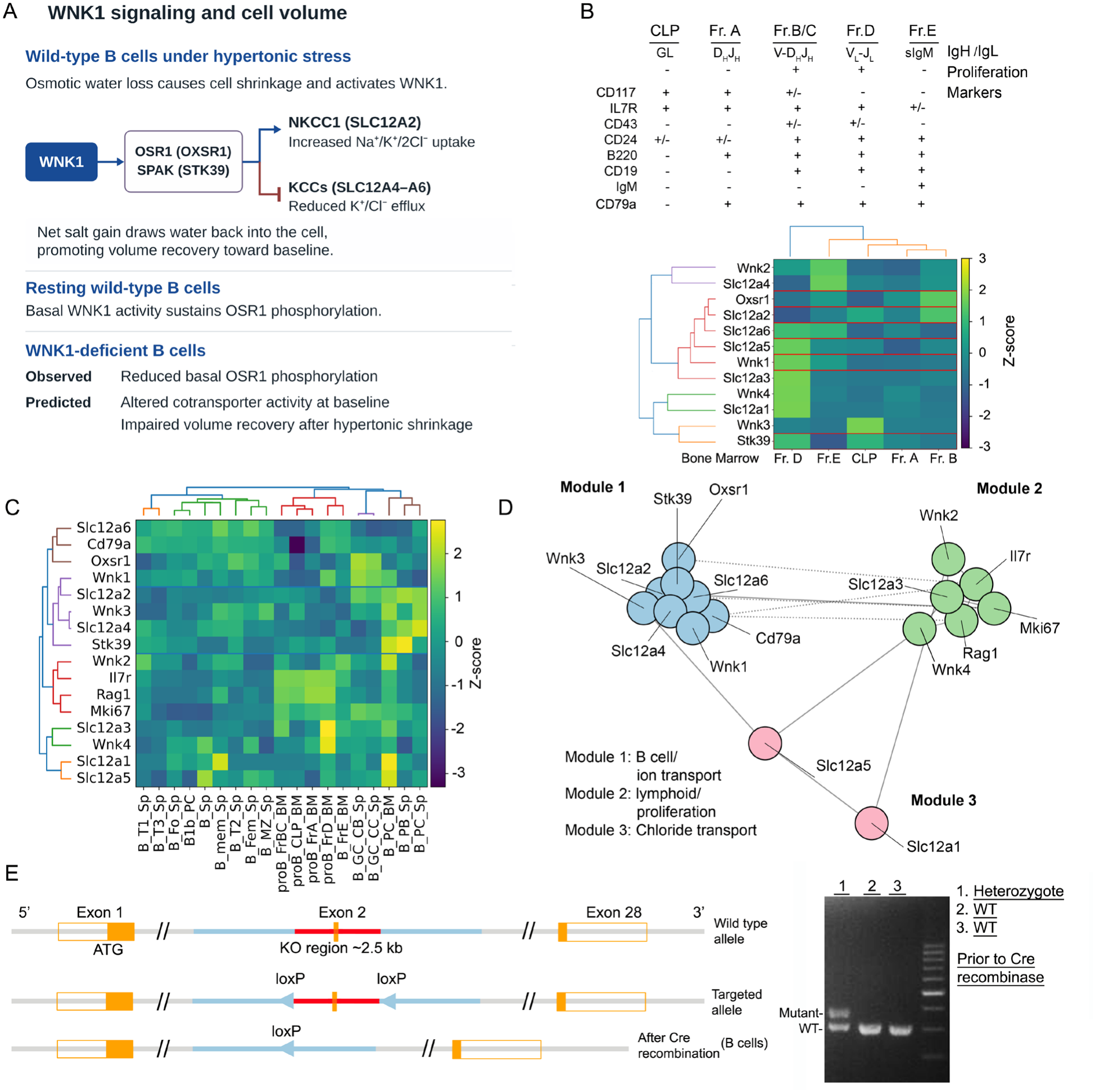
WNK1 signaling architecture and coordinated expression across B cell development. (**A**) Model of WNK1-dependent ion transport and cell volume regulation. In wild-type cells under hypertonic stress (top), osmotic water loss causes cell shrinkage and activates WNK1. WNK1 activates OSR1 (OXSR1) and SPAK (STK39), whose phosphorylation of cation–chloride cotransporters increase Na⁺, K⁺, and Cl⁻ uptake through NKCC1 (SLC12A2) and reduces K⁺ and Cl⁻ efflux through KCCs (SLC12A4–A6 shown). The resulting net salt gain favors water entry and volume recovery toward baseline. Under basal conditions (middle), tonic WNK1 signaling supports ion and volume homeostasis. In *Wnk1*-deficient B cells (bottom), the model predicts that WNK1 loss would alter cotransporter activity at baseline and impairs volume recovery after hypertonic shrinkage. (**B**) Heatmap showing expression of WNK pathway genes across early B cell developmental stages (CLP through Fraction F). Cell surface markers defining each developing bone marrow B cell subset are shown above the heatmap. Expression values were normalized and displayed as relative abundance. (**C**) Heatmap showing expression of WNK pathway genes and associated ion transport genes across developing and mature B cell populations. Expression values were log-transformed and row-normalized (Z-score). Hierarchical clustering was performed across developmental and mature B cell populations. (**D**) Gene co-expression network based on Pearson correlation (|r| ≥ 0.4) of normalized expression data across all analyzed B cell populations. Nodes represent genes and edges represent significant co-expression relationships. WNK pathway genes cluster with ion transport-associated genes. (**E**) Strategy for conditional deletion of *Wnk1*. The targeting construct contains loxP sites flanking exon 2, allowing Cre-mediated excision to generate the recombined allele. Representative PCR genotyping confirms successful targeting of the floxed allele prior to Cre-mediated recombination. PCR primers amplify the region spanning the distal loxP site, yielding a 302-bp floxed allele and a 235-bp wild-type allele; heterozygous mice exhibit both products.

To examine expression of the WNK1 signaling module during early bone marrow B cell development, we analyzed publicly available transcriptomic data spanning common lymphoid progenitors (CLPs) through Fraction F B cells[34]. Expression values were normalized by row-wise Z-score and visualized as a hierarchically clustered heatmap (**Figure 1B**). WNK pathway genes (*Wnk1, Oxsr1, Stk39,* and *Slc12a1–6*) are highlighted to indicate their positions within the global clustering pattern. Several components of the WNK signaling pathway displayed relatively high expression in bone marrow Fraction D cells compared with earlier developmental stages suggesting increased transcriptional representation of this pathway in pre-B cells (**Figure S1** & **Data S1**).

To determine how this expression pattern extended across mature B cell populations (**Figure S1 & Data S1**), we analyzed a curated panel of WNK pathway genes and ion transport–associated genes using log-transformed, row-normalized (Z-score) expression data from developing and mature B cell subsets[34]. Hierarchical clustering identified three major gene modules with distinct expression patterns across B cell populations (**Figure 1C**). Module 1 contained canonical WNK pathway components, including *Wnk1, Oxsr1, Stk39,* and several *Slc12* family members, which exhibited coordinated expression across multiple B cell subsets. Module 2 contained genes associated with lymphoid differentiation and proliferation, including *Il7r, Rag1, Wnk2, Wnk4, Slc12a3,* and *Mki67*, whereas Module 3 consisted primarily of *Slc12a1* and *Slc12a5*, which displayed a distinct expression profile (**Data S1**). In addition to enrichment in Fraction D cells, several WNK pathway genes exhibited increased expression in germinal center B cells and bone marrow plasma cells suggesting that WNK1-associated ion transport programs may also contribute to mature B cell activation and terminal differentiation.

Next, we examined the relationships among these genes by constructing a co-expression network using pairwise Pearson correlation coefficients calculated from the normalized expression data (**Figure 1D**). Gene pairs with absolute correlation coefficients of |r| ≥ 0.4 were retained for network analysis. The resulting network exhibited a modular organization that closely paralleled the three transcriptional modules identified by hierarchical clustering. Genes within each module displayed dense connectivity, whereas interactions between modules were comparatively sparse, supporting coordinated expression of WNK pathway genes with functionally related ion transport genes.

To investigate the function of WNK1 in B cells, we generated a conditional *Wnk1* allele by flanking exon 2 with loxP sites, permitting Cre-mediated excision and generation of a null allele (**Figure 1E**). To selectively ablate WNK1 in the B cell lineage, *Wnk1*^fl/fl^ mice were crossed with mb1*-*Cre mice, in which Cre recombinase is expressed under the control of the *Cd79a* promoter. Because *Cd79a* expression is initiated during the transition from common lymphoid progenitors to Fraction A cells and increases throughout B cell development[34, 35], this strategy targets WNK1 deletion early in B cell ontogeny.

### WNK1 deficiency causes profound attrition across the early pro–B to late pro-B/pre–B transition

Early B cell development in the bone marrow proceeds through defined Hardy fractions in a rapid, continuous manner, with progression from early progenitors to immature IgM⁺ B cells occurring over several days[36]. Using Hardy fraction staging we analyzed bone marrow B cell subsets in *Wnk1*^fl/fl^mb1-Cre mice versus those in control mice (**Figure 2A**). Total CD19^+^ B lineage cells were reduced to approximately 2% of control levels demonstrating a severe impairment in B cell production. Fraction A (pre-pro-B) cells were reduced to approximately 43% of control numbers, whereas Fraction B (early pro-B) cells declined to approximately 18% of controls. In contrast, Fractions C (late pro-B) and D (pre-B) were reduced to only 2–3% of control levels, and the downstream immature and recirculating mature B cell compartments were nearly absent (<1% of controls). Because mb1-Cre-mediated recombination begins during the Fraction A/early pro-B stage the most pronounced developmental attrition occurs across the early pro-B to late pro-B/pre-B transition. The abrupt reduction in cell numbers between Fractions B and C/D coincides with the developmental stage at which pre-B cell receptor signaling and proliferative expansion normally occur, identifying this interval as a principal point of developmental failure following WNK1 deletion. In addition to the marked reduction in B-lineage cells, the cellular composition of the bone marrow was altered. Neutrophils increased by approximately 45%, CD8^+^ T cells increased approximately twofold, and Ly6C^lo^ monocytes increased approximately sixfold relative to littermate controls (**Figure 2A**), a result consistent with substantial remodeling of the hematopoietic compartment accompanying the loss of B cell development.

**Figure 2.**
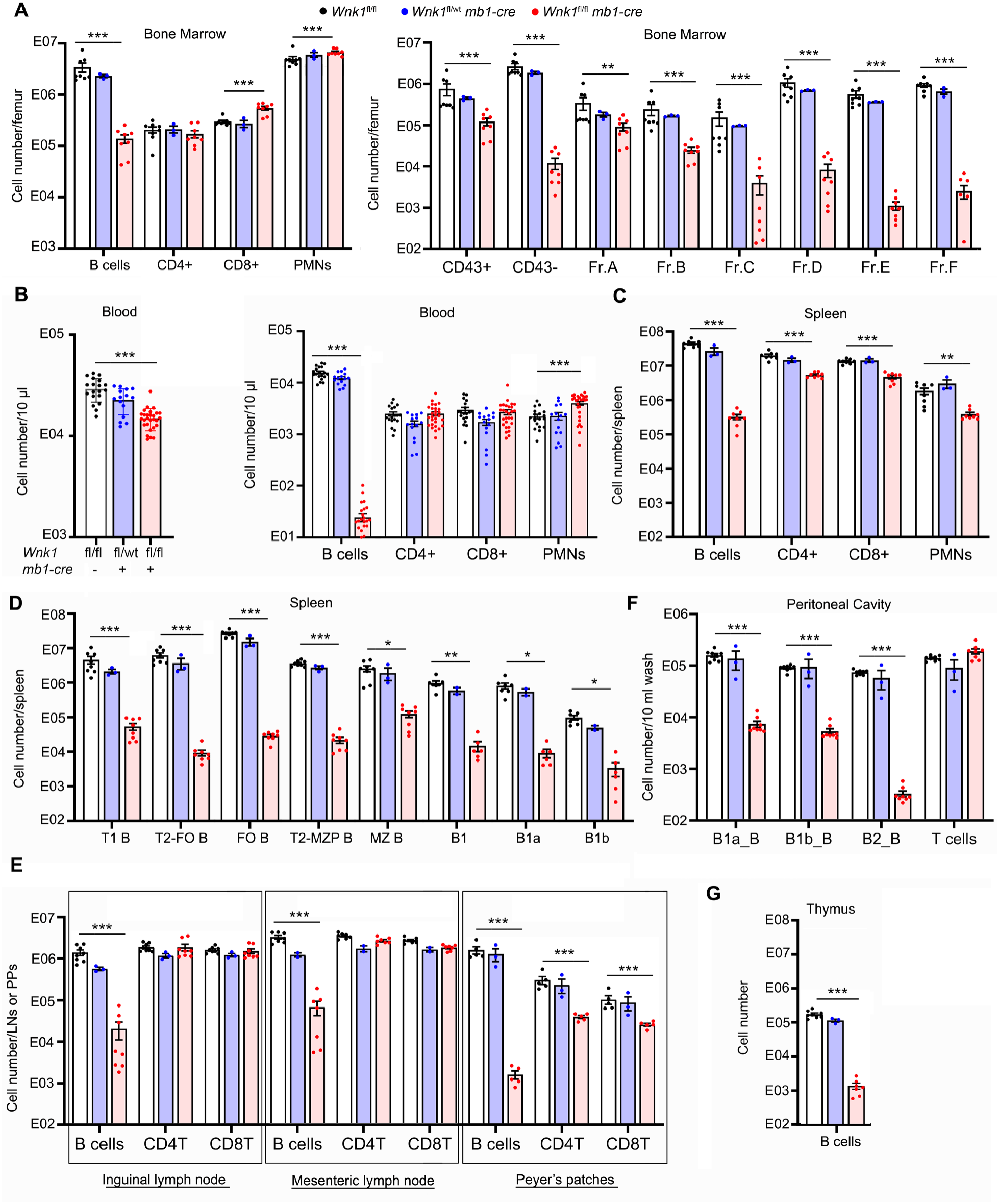
WNK1 is required for early B cell development and establishment of peripheral B cell compartments. Flow cytometric quantification of B cell developmental and mature populations in *Wnk1*^fl/fl^ (control, open bars), *Wnk1*^fl/wt^mb1-Cre (heterozygous B cell-specific deletion, blue), and *Wnk1*^fl/fl^mb1-Cre (homozygous B cell-specific deletion, pink) mice. (**A**) Bone marrow cellularity and absolute numbers of B cell developmental subsets defined according to the Hardy classification (Fractions A–F). (**B**) Absolute numbers of peripheral blood leukocyte populations.(**C**) Total splenic cellularity and absolute numbers of splenic B cells. (**D**) Absolute numbers of splenic B cell subsets, including transitional type 1 (T1), transitional type 2 (T2), follicular (FO), and marginal zone (MZ) B cells. (**E**) Total cellularity and B cell populations in peripheral lymph nodes, mesenteric lymph nodes, and Peyer’s patches. (**F**) Absolute numbers of peritoneal cavity B cell subsets.(**G**) Absolute numbers of thymic B cells. For panels A and C–G, data were pooled from three independent experiments (n = 8 control, n = 3 heterozygous, and n = 8 homozygous B cell-specific deletion mice). For panel B, data were pooled from six independent experiments (n = 19 control, n = 15 heterozygous, and n = 28 homozygous B cell-specific deletion mice). Absolute cell numbers are presented as log_10_-transformed values. Each symbol represents an individual mouse, and bars indicate the mean ± SEM. Statistical comparisons were performed using unpaired two-tailed Student’s *t* tests between each mutant genotype and littermate controls. *p < 0.05, **p < 0.005, ***p < 0.0005.

### Peripheral B cell compartments fail to establish or persist in the absence of WNK1

To determine how impaired bone marrow B cell development affected peripheral lymphoid tissues, we quantified B cell populations throughout the immune system. In peripheral blood, circulating B cells were nearly absent, representing approximately 0.15% of control levels, whereas neutrophils increased approximately twofold (**Figure 2B**). Total CD45^+^ leukocyte numbers were reduced by approximately 50%, reflecting the profound loss of the B cell compartment. The spleens of *Wnk1*^fl/fl^ mb1-Cre mice were markedly smaller and contained only approximately 20% of the total cellularity observed in control mice (**Figure 2C**). Although CD4^+^ and CD8^+^ T-cell numbers were modestly reduced (30–40% of controls), splenic B cells were depleted to approximately 0.1% of control levels indicating that the reduction in splenic cellularity was driven primarily by loss of the B cell lineage. Transitional (T1 and T2), follicular, and marginal zone B cell subsets were all profoundly reduced (**Figure 2D**). Despite the marked depletion in absolute cell numbers, the remaining splenic B cell population was relatively enriched for marginal zone phenotype cells. B cell depletion was similarly evident in other peripheral lymphoid tissues. Inguinal and mesenteric lymph nodes contained approximately 3% of the B cells present in control mice (**Figure 2E**). Peyer’s patches were markedly hypoplastic, exhibiting approximately 4% normal cellularity and virtually no detectable B cells (<0.1% of control levels) (**Figure 2E**). Within the peritoneal cavity total B cells were reduced to approximately 4% of control levels, with conventional B cells more severely affected than B-1 cells (**Figure 2F**). Thymic B cells were also nearly absent (<1% of controls), whereas overall thymic cellularity remained largely preserved (**Figure 2G**).

To determine whether the residual peripheral B cells had escaped Cre-mediated recombination, genomic DNA was isolated from sorted splenic B cells and analyzed by PCR using primers flanking exon 2 of *Wnk1*. B cells isolated from *Wnk1*^fl/fl^mb1-Cre mice contained the recombined allele confirming successful deletion of *Wnk1* (**Figure S2**). Together, these results demonstrate that WNK1 is required for efficient B cell development in the bone marrow and for the establishment of peripheral B cell compartments although a few B cells can persist in vivo in the absence of *Wnk1* expression.

### Ex vivo IL-7 culture fails to rescue B cell development following loss or inhibition of WNK kinases

To determine whether exogenous IL-7 could support B cell development in the absence of WNK1, bone marrow cells from *Wnk1*^fl/fl^ mb1-Cre mice and littermate controls were cultured in IL-7-containing medium, and DNA synthesis was assessed by EdU incorporation after 2 and 7 days of culture (**Figure 3A, B**). On day 2, cultures from control and WNK1-deficient mice contained comparable numbers of Fraction A cells. In contrast, WNK1-deficient cultures exhibited marked reductions in Fractions B/C, D, and E, closely paralleling the developmental defect observed in vivo. Although the absolute number of EdU+ cells was substantially reduced in the later fractions, EdU incorporation remained detectable indicating that a subset of WNK1-deficient cells retained the ability to enter S phase. By day 7, the differences between control and WNK1-deficient cultures had increased further resulting in a profound reduction in the recovery of developing B cells.

**Figure 3.**
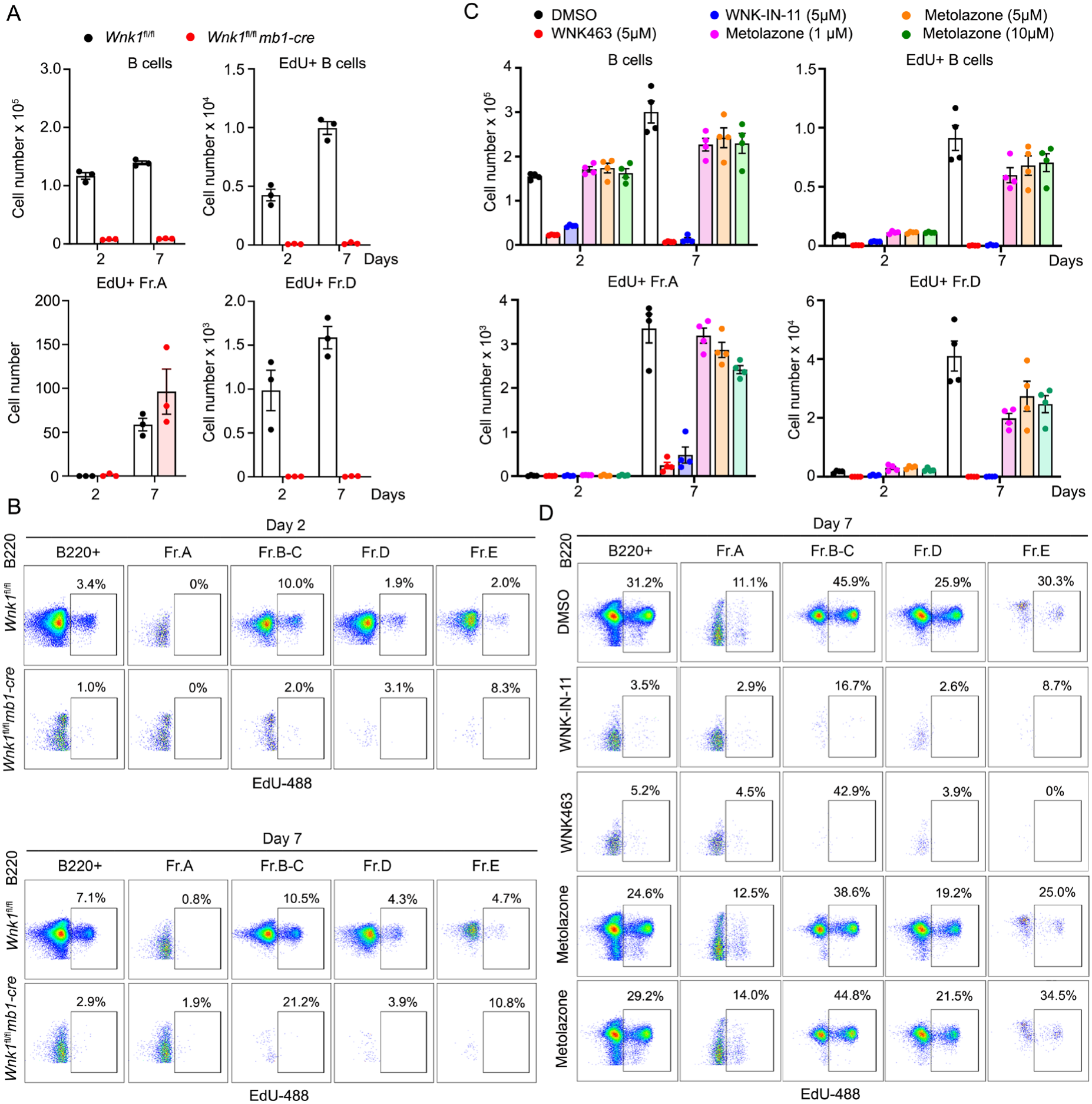
WNK1 supports IL-7–driven expansion and progression of developing B cells. Flow cytometric analysis of bone marrow B cell cultures maintained in IL-7. EdU-Alexa Fluor 488 was added 1.5 h before harvest to label cells undergoing DNA synthesis. (**A**) Absolute recovery of total and EdU+ Fraction A and Fraction D B cells from *Wnk1*^fl/fl^ (control) and *Wnk1*^fl/fl^ mb1-Cre cultures harvested after 2 or 7 days. (**B**) Representative flow cytometry plots showing Hardy fractions (A, B/C, D, and E) from control and *Wnk1*-deficient cultures on days 2 and 7. (**C**) Absolute recovery of total and EdU+ Fraction A and Fraction D B cells from wild-type cultures treated with vehicle (DMSO), WNK463, WNK-IN-11, or metolazone and harvested after 2 or 7 days. (**D**) Representative flow cytometry plots of day 7 cultures following treatment with vehicle (DMSO), WNK463, WNK-IN-11, or metolazone. For panels A and B, data shown are from one representative experiment using independent bone marrow cultures derived from three control and three homozygous B cell-specific deletion mice (n = 3 mice per genotype). For panels C and D, bone marrow cultures were independently established from four wild-type mice (n = 4 mice) and treated with vehicle (DMSO), WNK463 (5 μM), WNK-IN-11 (5 μM), or metolazone (1 or 10 μM). Bars indicate mean ± SEM. Similar results were obtained in at least three independent experiments.

To assess whether this phenotype reflected loss of WNK kinase activity rather than a kinase-independent function of WNK1, wild-type bone marrow cultures were treated with the structurally distinct WNK inhibitors WNK-IN-11 and WNK463 (**Figure 3C, D**). Both inhibitors closely phenocopied genetic deletion of *Wnk1*. While minimal effects were observed after 2 days of culture, by day 7 both inhibitors markedly reduced recovery of developing B cell fractions and decreased the number of EdU+ cells. The similar effects produced by two chemically unrelated inhibitors support the conclusion that WNK kinase activity is required for efficient IL-7-dependent expansion of developing B cells.

WNK1 regulates the activity of SLC12 family cation-chloride cotransporters through phosphorylation of the downstream kinases OSR1 and STK39. Because *Slc12a3* was expressed in developing B cells (**Figure 1**), we examined whether inhibition of SLC12A3 alone could account for the effects of WNK inhibition. In contrast to WNK463 and WNK-IN-11, treatment with the SLC12A3 inhibitor metolazone had little effect on B cell recovery or EdU incorporation (**Figure 3C, D**). These findings indicate that inhibition of SLC12A3 alone cannot reproduce the developmental defect caused by loss of WNK signaling. Additional downstream effectors of the WNK pathway likely contribute to IL-7-dependent expansion of developing B cells.

### WNK1 deficiency profoundly reduces mature B cells while sparing a residual plasma cell compartment

Given the near-complete loss of peripheral B cells in *Wnk1*^fl/fl^mb1-Cre mice, we next examined whether humoral immunity was similarly affected by measuring steady-state serum immunoglobulin concentrations. Despite the profound depletion of mature B cells, measurable circulating immunoglobulins persisted (**Figure 4A**). Serum IgM was maintained at approximately 40% of control levels and IgA at approximately 32%, whereas IgG subclasses were more severely affected. IgG1 and IgG2b concentrations were reduced to approximately 15% of control levels, while IgG2c and IgG3 were nearly undetectable (approximately 3% and 1% of control levels, respectively). Thus, although WNK1 deficiency markedly impaired humoral output, antibody production was not completely abolished.

**Figure 4.**
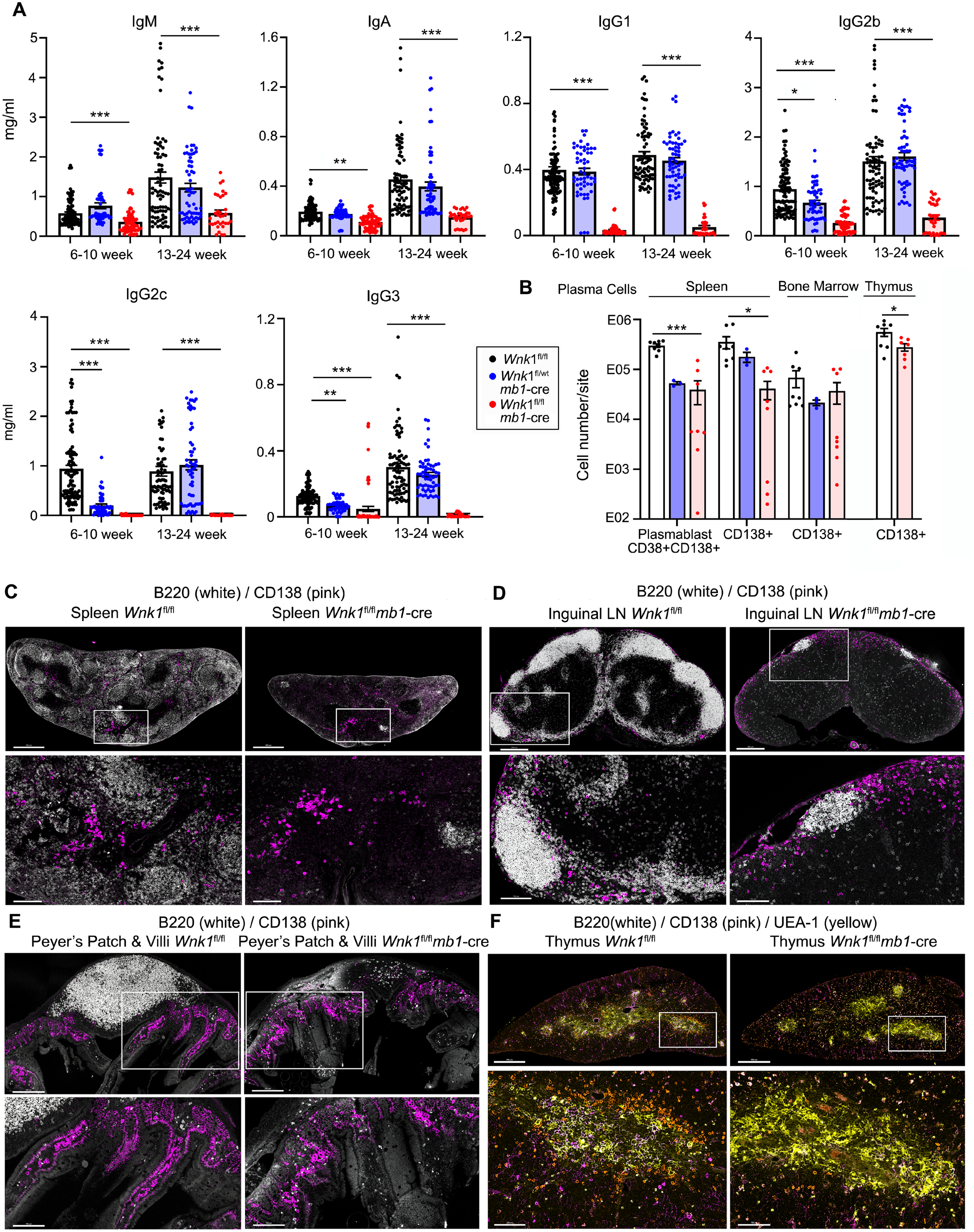
WNK1 deficiency disrupts humoral output while permitting limited plasma cell persistence. (**A**) Serum immunoglobulin levels in *Wnk1*^fl/fl^mb1-Cre, *Wnk1*^fl/wt^mb1-Cre and *Wnk1*^fl/fl^ mice. Concentrations of IgM, IgA, and IgG subclasses are shown. (**B**) Quantification of plasmablasts and CD138⁺ plasma cells in spleen, bone marrow, and thymus. Cell numbers are plotted on a log₁₀ scale. (**C-E**) Confocal images of indicated sections immunostained for B220 (B cells) and CD138 (plasma cells). (**F**) Confocal images of thymus sections immunostained for B220, CD138, and UEA-1. **I**n part A mice were analyzed at 6–10 weeks of age (n = 35 *Wnk1*^fl/fl^, n = 18 *Wnk1*^fl/wt^mb1-Cre, and n = 24 *Wnk1*^fl/fl^mb1-Cre mice) and 13–24 weeks of age (n = 26 *Wnk1*^fl/fl^, n = 20 *Wnk1*^fl/wt^mb1-Cre, and n = 11 *Wnk1*^fl/fl^mb1-Cre mice). Each serum sample was assayed in triplicate. Comparisons were performed separately within each age group. In part B data were pooled from three independent experiments (n = 8 *Wnk1*^fl/fl^, n = 3 *Wnk1*^fl/wt^ *mb1-Cre*, and n = 8 *Wnk1*^fl/fl^ *mb1-Cre* mice). Bars indicate mean ± SEM. Results were compared by unpaired t-test (*p < 0.05, **p < 0.005, ***p < 0.0005).

To determine whether the residual serum immunoglobulins were associated with persistent plasma cells, we quantified plasmablasts and CD138^+^ plasma cells by flow cytometry and examined their distribution by immunofluorescence microscopy. Plasma cell numbers were reduced by approximately 1–2 orders of magnitude in the spleen, bone marrow, and thymus (**Figure 4B**). However, considerable inter-animal variability was observed, with some mice exhibiting nearly complete plasma cell depletion and others retaining a small but readily detectable plasma cell population.

Histological analysis confirmed the flow cytometric findings. Spleens from *Wnk1*^fl/fl^mb1-Cre mice were markedly reduced in size, contained very few B220^+^ cells, and lacked organized B cell follicles. Nevertheless, discrete clusters of CD138^+^ plasma cells remained within the red pulp (**Figure 4C**). Similarly, lymph nodes exhibited markedly reduced B cell zones while retaining occasional CD138^+^ cells within the medullary region (**Figure 4D**). Peyer’s patches were frequently hypoplastic, although numerous CD138^+^ cells remained within the adjacent lamina propria (**Figure 4E**). Examination of the thymus revealed very few B220^+^ cells and only rare CD138^+^ plasma cells (**Figure 4F**). These results demonstrate that WNK1 is essential for establishing and maintaining normal peripheral B cell compartments, although a small residual plasma-cell compartment persists and is sufficient to sustain measurable steady-state antibody production.

### Pharmacologic inhibition of WNK kinases induces a coordinated metabolic–signaling transcriptional program in B cells

Because B cell-specific deletion of *Wnk1* resulted in near-complete loss of mature peripheral B cells, direct transcriptional analysis of WNK1-deficient mature B cells was not feasible. To identify WNK-dependent transcriptional programs independent of developmental defects, we analyzed RNA extracted from purified murine splenic B cells treated with WNK463, a highly potent, allosteric, and ATP-noncompetitive pan-WNK inhibitor. Although broad within the WNK family, WNK463 is highly selective for WNK kinases relative to the wider kinome[37]. To support these results, we performed a second experiment using WNK-IN-11, a potent, allosteric, ATP-noncompetitive WNK inhibitor with preferential activity toward WNK1[38]. The two inhibitors produced highly concordant transcriptional responses indicating that the observed changes primarily reflect inhibition of WNK kinase activity rather than compound-specific effects (**Figure 5A, Data S2-S4**). Comparison of individual genes demonstrated strong agreement in both the magnitude and direction of differential expression although a small subset of genes exhibited discordant responses (**Figure 5B, Data S5**). Preranked Gene Set Enrichment Analysis (GSEA) of the two independent RNA-seq experiments revealed overlapping transcriptional responses (**Figure 5C, Data S5**). Both inhibitors significantly enriched TNFα/NF-κB signaling, early estrogen response, and UV-response pathways with TNFα/NF-κB signaling showing particularly strong enrichment following WNK463 treatment. Additional pathways including the interferon-γ response, IL-2/STAT5 signaling, mTORC1 signaling, p53 signaling, hypoxia, and apoptosis showed concordant positive enrichment with both inhibitors although the statistical significance was generally stronger with WNK463. WNK463 treatment also prominently enriched pathways associated with translation, ribosome function, and MYC targets many of which showed similar directional changes following WNK-IN-11 treatment. Concordance was also observed among negatively enriched pathways including programs associated with membrane trafficking, G-protein and integrin signaling and lipid metabolism. The shared pathway signatures indicate a common transcriptional response to WNK inhibition characterized primarily by activation of inflammatory, stress-response, and cellular growth programs.

**Figure 5.**
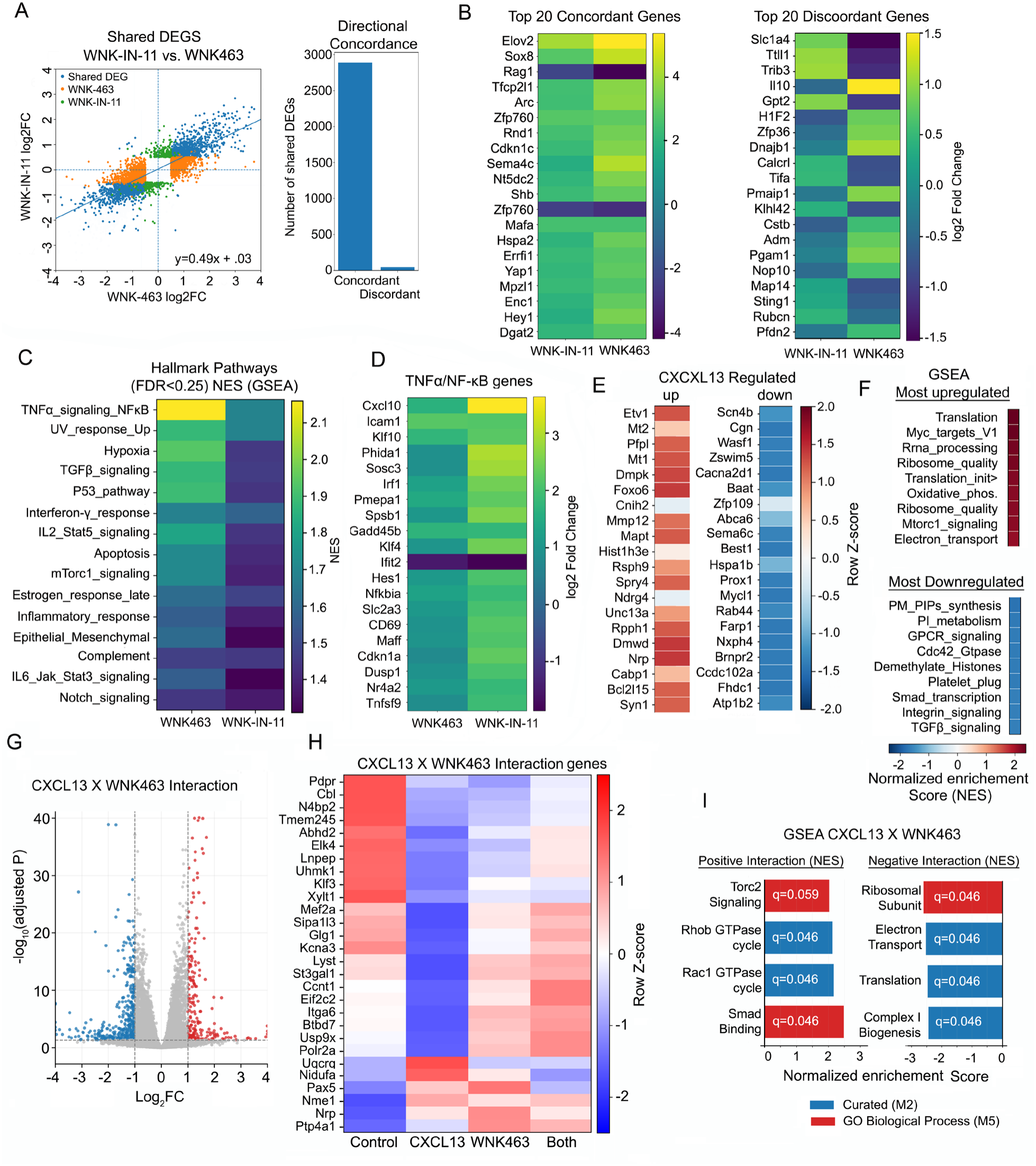
WNK kinase inhibition produces a conserved transcriptional response and modifies CXCL13-dependent gene expression. (**A**). Scatter plot comparing log_2_ fold changes between WNK463 and WNK-IN-11 treatments across shared genes. Each point represents a filtered/shared DEG. The dashed lines indicate zero-fold change. Genes are distributed across quadrants corresponding to concordant regulation. Pearson correlation analysis (R = 0.79, R² = 0.62). (**B**) Heatmaps of the top 20 concordantly regulated genes and top 20 discordantly regulated genes ranked by concordance of log₂ fold changes. Genes were selected from the intersection of filtered datasets (n = 1,663 shared genes) and ranked based on a concordance score defined as the product of log₂ fold changes from each dataset. (**C**) Shared Hallmark pathway enrichment analysis induced both inhibitors. (**D**) Shared NF-κB–associated target genes induced by WNK463 and WNK-IN-11. (**E**) Heatmaps showing the most significantly upregulated and downregulated protein-coding genes following CXCL13 treatment versus control and their responses across the indicated treatment contrasts. Differentially expressed genes were identified using DESeq2 (adjusted p < 0.05), non-coding RNAs were excluded, and genes were ranked by ascending adjusted P value. (**F**) Gene set enrichment analysis (GSEA) of CXCL13 treated compared with unstimulated control. Upper heatmaps show normalized enrichment scores (NES) for selected Hallmark pathways. Lower left panel depicts CXCL13-induced programs that are reduced in the presence of WNK463. Lower right panel shows CXCL13-induced programs that remain largely preserved with WNK463. Pathways shown were significantly enriched in CXCL13 versus control (FDR q < 0.25). NES values are displayed on a symmetric diverging scale. (**G**) Volcano plot of the CXCL13 × WNK463 interaction. Significant interaction genes (adjusted p < 0.05; |log₂FC| ≥ 1) are highlighted; 581 genes met these criteria. (**H**) Heatmap of the top 30 CXCL13 × WNK463 interaction genes across control, CXCL13, WNK463, and combined treatment. Group-mean expression is displayed as row Z-scores. (**I**) Preranked GSEA of the CXCL13 × WNK463 interaction. Selected pathways are shown by normalized enrichment score (NES); positive and negative NES indicate enrichment toward positive and negative interaction coefficients, respectively.

Because CXCL13 is a physiological activator of WNK1 signaling in B cells[29, 30], we asked whether WNK activity modifies the transcriptional response to CXCL13. We analyzed RNA sequencing data from RNA extracted from splenic B cells treated as follows: DMSO (4 hrs), WNK463 (4 hrs), and DMSO or WNK463 for 1 hr followed by addition of CXCL13 for 3 hrs (total 4 hrs). CXCL13 alone induced a distinct transcriptional response relative to unstimulated cells (**Figure 5E and Figure S3**). GSEA revealed a broad transcriptional response to CXCL13 in murine B cells (**Figure 5F**, **Data S6**). CXCL13 treatment strongly enriched pathways associated with protein synthesis and ribosome function and eukaryotic translation initiation. CXCL13 also increased enrichment of MYC target genes and mTORC1 signaling consistent with induction of an anabolic transcriptional program. In parallel, pathways related to mitochondrial activity and energy production were enriched, including oxidative phosphorylation, respiratory electron transport and mitochondrial translation. These data indicated that CXCL13 exposure induces a coordinated anabolic and bioenergetic transcriptional program in B cells marked by increased MYC/mTORC1-associated signaling, protein synthesis, and mitochondrial oxidative metabolism.

The CXCL13-induced transcriptional program was markedly altered by WNK kinase inhibition with many CXCL13-regulated genes displaying inhibition or reversal of their response following WNK463 treatment (**Figure S3A, B**). Gene set enrichment analysis of WNK463-sensitive CXCL13-regulated genes identified pathways associated with cholesterol homeostasis, oxidative phosphorylation, MYC target genes, the unfolded protein response, DNA repair, and mTORC1 signaling indicating that WNK activity contributes to CXCL13-dependent metabolic and biosynthetic reprogramming (**Figure S3B**). Consistent with these pathway-level changes, WNK463 attenuated CXCL13-dependent induction of genes involved in amino acid and one-carbon metabolism and translational control including *Asns, Psat1, Mthfd2, Bcat1,* and *Eif4ebp1*, while increasing expression of a distinct group of signaling and transcriptional regulators including *Socs1, Socs3, Errfi1, Sgk1, Tnfaip3,* and *Bcl6* (**Figure S3C**).

To distinguish an independent effect of WNK inhibition from specific modification of CXCL13-responsive transcription, the RNA-sequencing data were analyzed using a factorial model incorporating a CXCL13:WNK463 interaction term. This analysis identified 581 genes exhibiting a significant interaction (adjusted p < 0.05 and |log₂FC| ≥ 1; **Figure 5G, Data S7**). The most significant interaction genes displayed distinct expression patterns across control, CXCL13, WNK463, and combined CXCL13 plus WNK463 conditions, demonstrating that the combined response was not explained solely by the individual treatment effects (**Figure 5H**). Preranked GSEA of the interaction term identified positive interaction enrichment associated with SMAD binding, RAC1 and RHOB GTPase cycles, and TORC2 signaling, whereas negative interaction enrichment included respiratory electron transport, complex I biogenesis, ribosomal components, and translation (**Figure 5I)**. These findings indicate that WNK inhibition not only produces a broad transcriptional response but also modifies the CXCL13-responsive signaling, cytoskeletal, mitochondrial, and translational programs.

We also checked the impact of CXCL13 and WNK463 treatment on the expression of genes associated with glycolysis and lactate metabolism (**Figure S4**). CXCL13 increased *Ldha, Slc16a1/Mct1, Hk2, Pfkp, Pgk1*, and *Pkm2*. Notably, CXCL13 also strongly increased *Aars*, which encodes AARS1, a recently described lactate-responsive lactyltransferase, while decreasing *Ep300* and *Crebbp*. These metabolic changes were accompanied by substantial remodeling of B cell fate regulators including increased *Pax5*, decreased *Bcl6* and *Bach2*, a modest increase in *Irf4*, and decreased *Prdm1* and *Sdc1* without significant induction of *Xbp1* or *Aicda*. WNK463 produced an even stronger glycolytic/lactate-associated response, characterized by increased *Ldha, Slc16a1, Slc2a1, Hk2, Pgk1,* and *Pkm2*, but, in contrast to CXCL13, markedly decreased *Aars* while increasing *Aars2*. WNK inhibition also strongly increased *Irf4*, *Pax5*, *Bcl6*, *Spib*, and *Ell2* while suppressing *Bach2*, *Sdc1*, and *Aicda* without induction of *Prdm1* or *Xbp1*. Addition of WNK463 to CXCL13-treated cells further increased *Ldha*, *Slc16a1*, glycolytic genes, and *Irf4*, while decreasing *Aars* and *Aicda*. Together, these results suggest that CXCL13 and WNK signaling regulate the coupling between B cell metabolic state and differentiation-associated transcription and raise the possibility that altered lactate availability and lactylation contribute to B cell fate regulation.

### Inhibition of WNK kinases induces a shared transcriptional response with osmotic stress

Acute inhibition of WNK1 signaling in leukocytes alters ion transport such that cells lose volume similar to cells exposed to hypertonic conditions[39]. To model hypertonic stress in B cells we exposed the cells to various sorbitol concentrations and assessed WNK1 phosphorylation at T60 and Osr1 phosphorylation at T185. Increasing concentrations of sorbitol progressively increased the phosphorylation of both proteins (**Figure 6A**). The pT60 WNK1 immunoblot revealed an upward shift in the WNK1 bands consistent with increasing phosphorylation. Evaluating the Osr1 phosphorylation kinetics following exposure to 0.2 molar sorbitol showed a rapid increase that persisted (**Figure 6A**). Hypothesizing that WNK1 signaling inhibition triggers a hypertonic stress type response, we compared transcriptional profiles of murine B cells treated with WNK-IN-11 to those exposed to 0.1 M sorbitol. Differential gene expression analysis revealed a substantial overlap between the two conditions with 67% of the WNK-IN-11 differentially expressed genes (DEGs) shared with the Sorbitol DEGs. Among these shared genes, expression changes were highly concordant, with a positive correlation in log₂ fold change (Pearson r = 0.852) indicating that the two perturbations elicit a partially overlapping transcriptional response. This partial concordance suggests that osmotic stress and pharmacologic inhibition perturb overlapping components of a WNK1-dependent homeostatic state (**Figure 6A-D, Data S8**). Heatmap analysis of concordantly regulated genes confirmed consistent directionality and magnitude of expression changes across conditions (**Figure 6E, F**). Gene set enrichment analysis revealed significant enrichment of the Hallmark “TNFα signaling via NF-κB” and “Estrogen Response Early” pathways in both WNK-IN-11 and sorbitol-treated cells. Genes contributing to these enrichments included immediate early response genes such as *Fos, Fosb, Jun, Atf3, Dusp1, Ier3,* and *Egr1*, as well as canonical NF-κB targets including *Nfkbia*, *Tnfaip3*, and *Nfkbiz* (**Figure 6G, H**). Both conditions also exhibited enrichment of stress-associated pathways, including the Hallmark “UV Response,” with induction of genes such as *Gadd45a/b/g*, *Cdkn1a*, *Sesn2*, and *Hspa5*, a result consistent with activation of stress adaptation programs. Both treatments induced unfolded protein response (UPR)–associated genes, including *Hspa5* and *Ddit3*. However, osmotic stress elicited a more pronounced integrated stress response as evidenced by selective induction of *Atf4* and increased expression of *Xbp*1, which were not comparably induced by WNK kinase inhibition. These findings indicate that while both perturbations converge on shared transcriptional programs, osmotic stress imposes a greater burden on proteostatic and translational control mechanisms.

**Figure 6.**
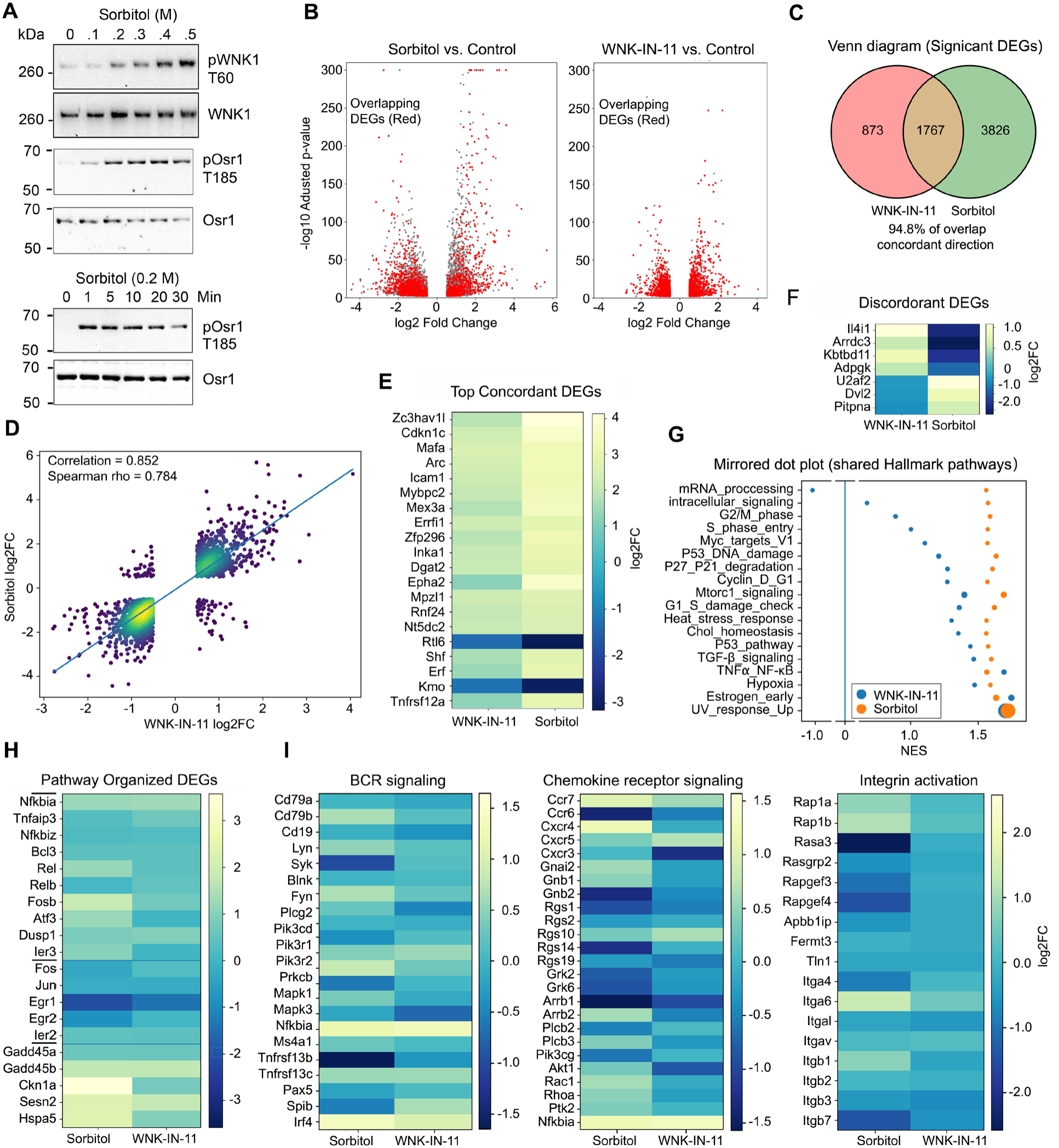
WNK kinase inhibition partially phenocopies osmotic stress while revealing pathway-level divergence. (**A**) Immunoblots of lysates from murine splenic B cells treated with various concentrations of sorbitol assessing pOSR1 and pWNK1 levels (above). Immunoblots of lysates from murine splenic B cells treated with 0.2 M sorbitol for various durations assessing pOSR1 (below). (**B**) Volcano plots of WNK-IN-11 and sorbitol treatments. Genes differentially expressed in both conditions are highlighted in red. (**C**) Distribution of significant genes unique to each treatment or shared between treatments. (**D**) Correlation analysis of overlapping genes. Quadrants reflect concordant and discordant regulation. (**E,F**) Heat maps of top concordant and discordant overlapping genes among the top DEGs shared between conditions. (**G**) Mirror dot plot of significantly enriched Hallmark pathways. Each pathway is plotted by normalized enrichment score (NES) for WNK-IN-11 and sorbitol. Dot size scales with −log10(FDR). (**H**) Heatmap of differentially expressed genes organized by pathway, highlighting shared and distinct transcriptional responses between treatments. (**I**) Heatmaps of genes associated with B cell receptor (BCR) signaling, chemokine receptor signaling, and integrin activation, comparing expression changes following sorbitol and WNK-IN-11 treatment

Differential gene expression analysis also revealed that sorbitol and WNK kinase inhibition caused broad transcriptional perturbations across BCR, chemokine receptor, and integrin signaling pathways in mature B cells (**Figure 6I, Data S8**). A high proportion of genes within each pathway exhibited statistically significant changes in expression (adjusted p < 0.05) indicating widespread pathway involvement. However, gene set–level analysis incorporating both fold change and statistical significance demonstrated that only the integrin signaling pathway showed evidence of coordinated regulation. Specifically, integrin-associated genes were consistently shifted toward downregulation, most prominently in response to sorbitol treatment with a trend toward statistical significance in permutation-based testing (p ≈ 0.06). In contrast, BCR and chemokine receptor signaling pathways displayed mixed directional changes despite numerous significantly altered genes, and did not exhibit significant enrichment, suggesting a lack of coherent pathway-level activation or suppression.

### A conserved homeostatic transcriptional signature emerges following pharmacologic inhibition of WNK kinases and osmotic stress

To define a core transcriptional program associated with disruption of WNK1-dependent homeostasis, we compared gene expression changes across WNK-IN-11, WNK463, and sorbitol-treated cells. Comparison of WNK463 and sorbitol responses revealed a substantial overlap in differentially expressed genes (**Figure 7A, B; Data S9**) with strong concordance in gene expression changes (**Figure 7C, D**). Gene set enrichment analysis further demonstrated highly similar pathway activation between these conditions (**Figure 7E**) extending observations made with WNK-IN-11. Integration of all three conditions identified 1,206 genes shared across the WNK-IN-11, WNK463, and sorbitol DEG sets (**Figure 7F, G; Data S10**). Of the 1,206 shared DEGs, 1,148 showed concordant directionality across all three conditions (542 upregulated and 606 downregulated), whereas 58 showed discordant regulation. Genes upregulated across all three conditions were enriched for immediate early response and NF-κB associated programs, as well as stress and proteostasis-related pathways (**Figure 7G, H**).

**Figure 7.**
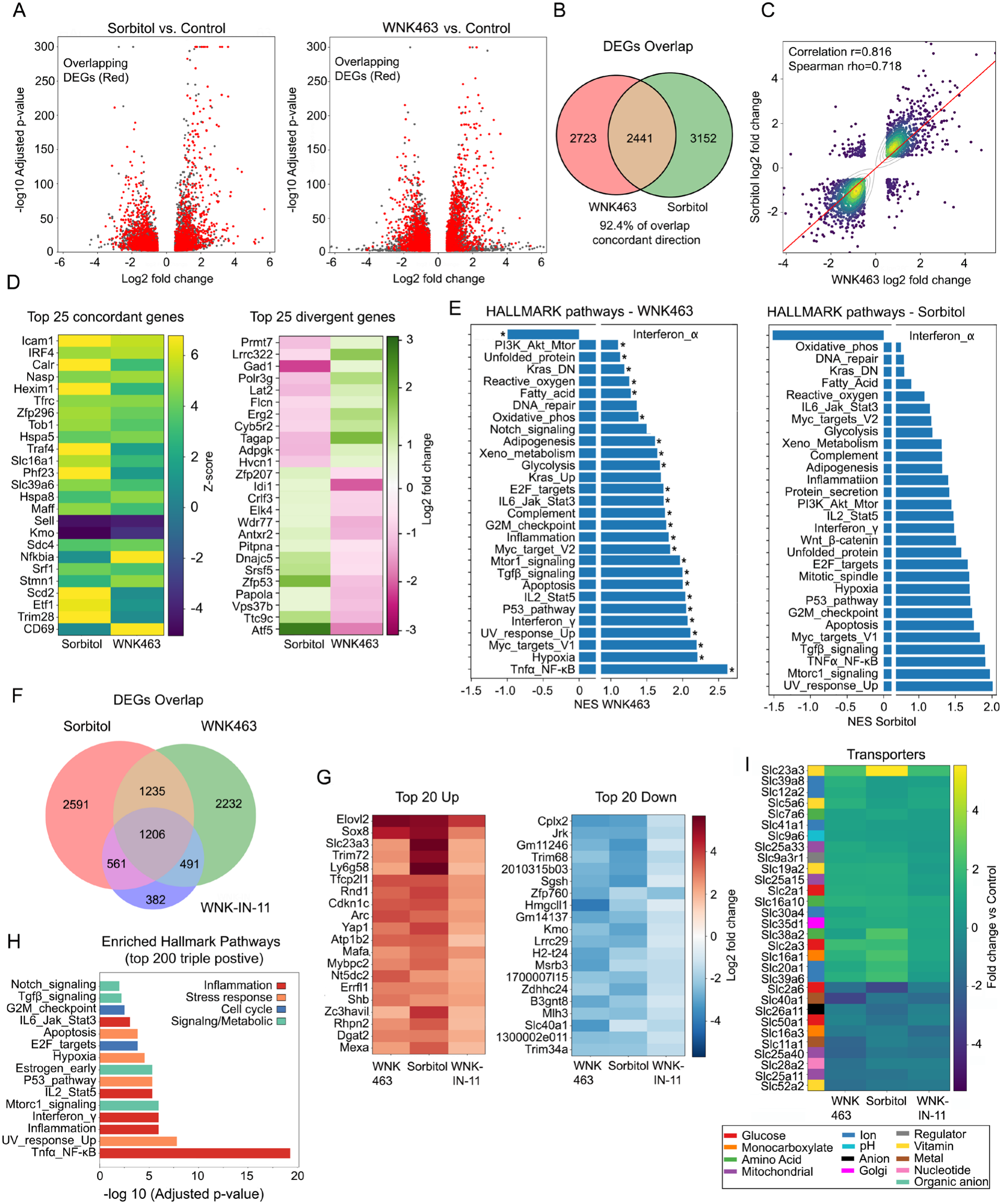
A conserved transcriptional program emerges following WNK kinase inhibition and osmotic stress. (**A**) Volcano plots showing differential gene expression in murine splenic B cells treated for 4 h with WNK463 (5 μM) or sorbitol (0.1 M) relative to their respective controls. Differentially expressed genes (DEGs) were defined as adjusted p < 0.005 and |log₂ fold change| ≥ 0.5. Genes differentially expressed in both conditions are highlighted. (**B**) Venn diagram showing the overlap between DEGs identified following WNK463 treatment and sorbitol exposure, including shared and condition-specific DEGs. (**C**) Scatter plot comparing log₂ fold changes of DEGs shared between the WNK463 and sorbitol conditions. Each point represents a shared DEG. Concordant and discordant changes illustrate the similarity and divergence of the transcriptional responses. Pearson and Spearman correlation coefficients are indicated. (**D**) Heatmaps showing the top 25 concordantly regulated and top 25 divergently regulated genes between WNK463 and sorbitol conditions. (**E**) Preranked gene set enrichment analysis (GSEA) showing significantly enriched Hallmark pathways following WNK463 treatment or sorbitol exposure. Bars indicate normalized enrichment scores (NES). Asterisks indicate pathways meeting the specified FDR threshold (q < 0.05) (**F**) Venn diagram showing the overlap of DEGs following WNK463 treatment, WNK-IN-11 treatment, and sorbitol exposure. DEGs were defined as adjusted p < 0.005 and |log₂ fold change| ≥ 0.5. A total of 1,206 DEGs were shared among all three conditions. (**G**) Heatmaps showing the top 20 concordantly upregulated and top 20 concordantly downregulated genes across WNK463, WNK-IN-11, and sorbitol conditions. (H) Enriched Hallmark pathways among the top 200 concordantly upregulated genes across WNK463, WNK-IN-11, and sorbitol conditions. Bars indicate −log₁₀(adjusted p value). (**I**) Heatmap showing changes in expression of selected transporter genes following WNK463, WNK-IN-11, and sorbitol treatment, illustrating shared and treatment-specific regulation of genes involved in ion transport, nutrient transport, and metabolic homeostasis.

Sorbitol exposure and pharmacologic inhibition of the WNK pathway (WNK463 and WNK-IN-11) produced highly concordant effects on transporter gene expression in murine B cells (**Figure 7I**). A variety of transporters and ion channels have been implicated in lymphocyte function[40]. A shared set of transporter genes including those involved in glucose uptake (Slc2a1/3), amino acid transport (Slc38a2, Slc7a6), ion and osmotic balance (Slc12a2, Slc39a6/8, Slc41a1), and vitamin/cofactor supply (Slc19a2, Slc5a6) were upregulated across all three conditions suggesting activation of a common adaptive program that supports energy acquisition, osmotic homeostasis, and metabolic resilience. Conversely, a distinct group of transporters including those linked to mitochondrial metabolism (Slc25a11), lactate export (Slc16a3), intracellular sugar handling (Slc2a6, Slc50a1), and metal trafficking (Slc11a1, Slc40a1), were uniformly downregulated by all treatments indicating suppression of pathways associated with high metabolic flux, intracellular transport, and specialized immune functions. Together, these findings point to a shared cellular response to both osmotic stress and WNK inhibition characterized by prioritization of essential nutrient uptake and ion balance while downregulating energetically costly or non-essential transport processes.

## Discussion

This study identifies WNK1 as an essential determinant of B cell developmental fitness and humoral immune competence. Conditional deletion of Wnk1 in the B cell lineage resulted in profound attrition that became most pronounced across the pro–B to pre–B interval culminating in near-complete loss of peripheral B cell compartments. Despite the cellular severity residual baseline immunoglobulin production persisted, whereas class-switched IgG subclasses were disproportionately compromised consistent with an impairment in high-threshold, antigen-driven humoral programs.

The most prominent numerical collapse was observed at the early pro–B to late pro–B/pre–B transition. This developmental window coincides with productive heavy-chain rearrangement, pre-BCR assembly, and a proliferative burst that depends on robust propagation of Lyn–Syk–BLNK–PLCγ2 and PI3K–Akt networks[2, 11]. Because mb1-Cre initiates recombination during early B-lineage stages the present data do not allow firm separation of lineage establishment from early developmental progression. Nonetheless, the magnitude and steepness of attrition at fraction C/D strongly implicate a failure of checkpoint passage and/or maintenance of cellular fitness under intense signaling and proliferative demand. We propose that WNK1 contributes to checkpoint robustness by maintaining ionic and volume homeostasis, thereby preserving a biophysical environment permissive for efficient receptor signaling. Potential mechanisms include changes in molecular crowding, cytoplasmic viscosity, membrane tension, and cytoskeletal mechanics, each of which can influence receptor clustering, signalosome assembly, and phosphorylation kinetics. Under this model, loss of WNK1 would reduce the capacity to sustain signaling amplitude and duration, thereby rendering cells vulnerable to apoptotic elimination during proliferative checkpoints.

The global depletion of peripheral B cell compartments likely reflects both reduced developmental output and impaired capacity of surviving cells to access or remain within supportive niches. WNK1 has been implicated in chemokine-induced migration and integrin-mediated adhesion in lymphocytes[27, 29, 30], processes required for CXCR5-directed follicular positioning and dynamic scanning of antigen-bearing stromal and dendritic cells. Disruption of this coupling could limit access to survival factors and impair the spatial organization required for productive antigen-driven responses.

The isotype hierarchy observed in serum immunoglobulin levels is consistent with a disproportionate requirement for WNK1 in class-switched humoral programs. Germinal center reactions require repeated cycles of antigen capture, T cell help, and rapid proliferation while maintaining stringent selection[16]. Class-switch recombination and differentiation into class-switched plasma cells depend on sustained integration of BCR, CD40, and cytokine signaling. The near ablation of IgG2c and IgG3 and substantial reduction of IgG1 and IgG2b are consistent with a failure to sustain these integrated signaling programs. Partial preservation of IgM and IgA could reflect lower-threshold basal output or persistence of long-lived plasma cells despite WNK1 deletion.

The factorial transcriptional analysis further indicates that WNK signaling does not simply operate in parallel with chemokine receptor signaling but modifies the transcriptional response to CXCL13. The identification of 581 significant CXCL13 × WNK463 interaction genes demonstrate that the combined response cannot be explained solely by addition of the individual treatment effects. Positive interaction enrichment involving RAC1/RHOB GTPase cycles, TORC2 signaling, and SMAD-associated functions is consistent with a role for WNK signaling in coordinating receptor-dependent signaling and cytoskeletal organization. Conversely, negative interaction enrichment of mitochondrial respiratory, ribosomal, and translational programs suggests that disruption of WNK-dependent ionic homeostasis alters the metabolic and biosynthetic context in which CXCL13 signaling occurs. These results extend the established role of WNK1 in chemokine-driven migration by suggesting that WNK-dependent homeostasis also shapes downstream transcriptional output.

Our transcriptional analysis revealed that genes upregulated in response to WNK inhibition or sorbitol treatment are enriched for inflammatory and stress-associated pathways including TNF-α/NF-κB signaling, interferon responses, IL-2/STAT5 signaling, and mTORC1 activity. These programs are driven by canonical immediate-early and feedback regulators such as *Cdkn1a, Irf1, Cxcl10, Nfkbia,* and *Icam1* consistent with activation of stress-responsive transcriptional circuits. In parallel, genes suppressed across conditions represent core homeostatic functions including chromatin regulation, DNA repair, vesicle trafficking, and mitochondrial metabolism. The coordinated repression of these pathways suggests a shift away from maintenance and proliferative programs toward stress adaptation.

One interpretation of this transcriptional reprogramming is that WNK signaling functions as a buffering system that stabilizes intracellular ionic conditions required for metabolic and trafficking processes. Disruption of WNK activity may perturb ion gradients and membrane properties triggering activation of stress-sensing pathways such as NF-κB, p38 MAPK, and STAT signaling. These responses promote inflammatory gene expression while imposing cell cycle constraints and suppressing energetically demanding processes. Together, these data support a model in which WNK signaling integrates osmotic homeostasis with immune signaling, and its disruption induces a coordinated adaptive state that prioritizes stress resilience over proliferative fitness.

A prior study using inducible deletion of Wnk1 in mature B cells established that WNK1 is required for migration, adhesion, proliferation, and B–T cell collaboration, thereby enabling germinal center formation and effective antibody responses[29]. In contrast, our mb1*-*Cre model reveals a substantially earlier and more fundamental requirement for WNK1 in B cell biology. Conditional deletion at the onset of B lineage commitment results in catastrophic collapse across the pro–B to pre–B transition and near-complete failure to establish peripheral B cell compartments. This developmental phenotype is considerably more severe than that observed with acute deletion in mature cells and indicates that WNK1 is not limited to regulating mature B cell dynamics but is essential for sustaining developmental progression under conditions of high signaling and proliferative demand. Despite these differences in timing and magnitude, both studies converge in demonstrating that WNK1 integrates antigen receptor, chemokine, and costimulatory pathways to coordinate B cell function.

Taken together our findings support a unified model in which WNK1 acts as a central regulator of signaling stability across the B cell life cycle. In mature B cells, WNK1-dependent control of migration, adhesion, and activation can be interpreted as a requirement for maintaining coordinated signal integration during immune responses. Our study extends this concept by showing that, at earlier developmental checkpoints disruption of WNK1-dependent ionic and biophysical homeostasis destabilizes signaling thresholds leading to failure of checkpoint passage and loss of developmental fitness. In this framework, the mature B cell defects described previously represent downstream manifestations of impaired signaling robustness, whereas the profound developmental collapse observed here reflects the heightened sensitivity of pre-B cells to perturbations in signaling amplitude, duration, and metabolic coupling. Together, these studies position WNK1 as a biophysical integrator that preserves signaling fidelity from early B cell development through germinal center responses.

### Limitations and future directions

A limitation of this study is that mb1*-*Cre initiates recombination early in B-lineage development, preventing precise temporal dissection of WNK1 requirements at the earliest stages of lineage establishment. Mechanistically, direct measurements of calcium flux, phosphorylation dynamics of proximal BCR kinases, cell volume changes and markers of replicative stress in WNK1-deficient progenitors will help establish how ion homeostasis interfaces with receptor signaling during checkpoint transitions.

## Resource availability

## Lead contact

- Requests for further information and resources should be directed to and will be fulfilled by the lead contact.

## Materials availability

- All unique/stable reagents generated in this study are available from the lead contact with a completed materials transfer agreement.

## Data and code availability

- Data reported in this paper will be shared by the lead contact upon request.
- This paper does not include or rely on any original code.

Any additional information required to reanalyze the data reported in this paper is available from the lead contact upon request.

## Acknowledgements

This research was supported by the Intramural Research Program of the National Institutes of Health (NIH). The contributions of the NIH author(s) were made as part of their official duties as NIH federal employees, are following agency policy requirements, and are considered Works of the United States Government. However, the findings and conclusions presented in this paper are those of the author(s) and do not necessarily reflect the views of the NIH or the U.S. Department of Health and Human Services.

## Author contributions

Conceptualization, I.Y.H. and J.H.K.; methodology, I.Y.H., C.P., and J.H.K.; investigation, I.Y.H., C.P., and J.H.K.; writing—original draft, J.H.K.; writing—review & editing, C.P., I.Y.H., and J.H.K.; funding acquisition, J.H.K.; resources, J.H.K.; supervision, J.H.K.

## Declaration of generative AI and AI-assisted technologies

During the preparation of this work, the authors used generative AI and AI-assisted technologies to assist with manuscript preparation and the analysis of RNA sequencing data.

## Key Resource Table

| **REAGENT or RESOURCE** | **SOURCE** | **IDENTIFIER** |  |
|---|---|---|---|
| Antibodies |  |  |  |
| Biotin anti-mouse CD19 (clone 1D3) | BD Biosciences | Cat# 573794<br>RRID: AB_394593 |  |
| Biotin anti-mouse CD117 (clone 1B8) | BD Biosciences | Cat# 553353<br>RRID: AB_394804 |  |
| Biotin anti-mouse CD11b (clone M1/70) | BD Biosciences | Cat# 553309<br>RRID: AB_394773 |  |
| Biotin anti-mouse CD11c (clone HL3) | BD Biosciences | Cat# 553800<br>RRID: AB_395059 |  |
| Biotin anti-mouse CD3e (clone 145-2C11) | BD Biosciences | Cat# 553060<br>RRID: AB_394593 |  |
| Biotin anti-mouse CD4 (clone GK1.5) | BioLegend | Cat# 100404<br>RRID: AB_312689 |  |
| Biotin anti-mouse CD8 (clone 53-6.7) | BioLegend | Cat# 100704<br>RRID: AB_312743 |  |
| Biotin anti-mouse Gr-1 (clone RB6-8C5) | BD Biosciences | Cat# 1088430<br>RRID: AB_394641 |  |
| Biotin anti-mouse NK1.1 (clone PK136) | BD Biosciences | Cat# 553163<br>RRID: AB_394675 |  |
| Biotin anti-mouse TCRγδ (clone GL3) | BD Biosciences | Cat# 553176<br>RRID: AB_394687 |  |
| Biotin anti-mouse B220 (clone RA3-6B2) | BD Biosciences | Cat# 553086<br>RRID: AB_394615 |  |
| FITC anti-mouse CD45R/B220 (clone RA3-6B2) | BD Biosciences | Cat# 561877<br>RRID: AB_394618 |  |
| APC anti-mouse/human CD45R/B220 (clone RA3-6B2) | BioLegend | Cat# 103212<br>RRID: AB_312997 |  |
| Brilliant Violet 785™ anti-mouse/human CD45R/B220 (clone RA3-6B2) | BioLegend | Cat# 103246<br>RRID: AB_2563256 |  |
| PE anti-mouse Ly-51 (BP-1, clone 6C3) | BioLegend | Cat# 108308<br>RRID: AB_313365 |  |
| FITC anti-Mouse CD3 Molecular Complex (clone 17A2) | BD Biosciences | Cat# 555274<br>RRID: AB_395698 |  |
| Brilliant Violet 421™ anti-mouse CD3 (clone 17A2) | BioLegend | Cat# 100228<br>RRID: AB_2562553 |  |
| Pacific Blue™ anti-mouse CD38 (clone 90) | BioLegend | Cat# 102720<br>RRID: AB_10613468 |  |
| Brilliant Violet 421™ anti-mouse CD4 (clone GK1.5) | BioLegend | Cat# 100438<br>RRID: AB_11203718 |  |
| Brilliant Violet 605™ anti-mouse CD4 (clone GK1.5) | BioLegend | Cat# 100451<br>RRID: AB_2564591 |  |
| Brilliant Violet 421™ anti-mouse CD5 (clone 53-7.3) | BioLegend | Cat# 100629<br>RRID: AB_2565430 |  |
| PerCP/Cyanine5.5 anti-mouse CD5 (clone 53-7.3) | BioLegend | Cat#100624<br>RRID: AB_2563433 |  |
| PE/Cyanine5 anti-mouse CD8a (clone 53-6.7) | BioLegend | Cat# 100710<br>RRID: AB_312749 |  |
| Brilliant Violet 421™ anti-mouse CD8a (clone 53-6.7) | BioLegend | Cat# 100738<br>RRID: AB_11204079 |  |
| Brilliant Violet 650™ anti-mouse/human CD11b (clone M1/70) | BioLegend | Cat# 101259<br>RRID: AB_2566568 |  |
| Brilliant Violet 785™ anti-mouse CD11c (clone N418) | BioLegend | Cat# 117336<br>RRID: AB_2565268 |  |
| FITC anti-mouse CD11c (clone N418) | BioLegend | Cat# 117306<br>RRID: AB_313775 |  |
| PE/Cyanine7 anti-mouse CD11c (clone HL3) | BD Biosciences | Cat# 558079<br>RRID: AB_647251 |  |
| PE/Dazzle™ 594 anti-mouse CD19 (clone 6D5) | BioLegend | Cat# 115554<br>RRID: AB_2564001 |  |
| FITC anti-mouse CD21/CD35 (CR2/CR1) Antibody | BioLegend | Cat# 123408<br>RRID: AB_940405 |  |
| Brilliant Violet 785™ anti-mouse CD23 (clone B3B4) | BioLegend | Cat# 101645<br>RRID: AB_3083099 |  |
| PE anti-mouse CD23 (clone B3B4) | BioLegend | Cat# 101608<br>RRID: AB_312833 |  |
| Brilliant Violet 421™ anti-mouse CD24 (clone M1/69) | BioLegend | Cat#101820;<br>RRID: AB_572011 |  |
| APC anti-mouse CD43 (clone S7) | BD Biosciences | Cat# 560663<br>RRID: AB_1727479 |  |
| APC/Fire™ 750 anti-mouse CD43 (clone S11) | BD Biosciences | Cat# 143216<br>RRID: AB_2800663 |  |
| FITC anti-mouse CD43 (clone S7) | BD Biosciences | Cat# 561856<br>RRID: AB_394747 |  |
| Brilliant Violet 711™ anti-mouse CD45 (clone 30-F11) | BioLegend | Cat# 103147<br>RRID: AB_2564383 |  |
| APC anti-mouse CD62L (clone MEL-14) | BioLegend | Cat# 104412<br>RRID: AB_313099 |  |
| APC anti-mouse CD93 (clone AA4.1) | BioLegend | Cat# 136510<br>RRID: AB_2275868 |  |
| APC/Cyanine7 anti-mouse CD117 (clone ACK2) | BioLegend | Cat# 135136<br>RRID: AB_2632809 |  |
| PE anti-mouse CD138 (clone 281-2) | BD Biosciences | Cat# 553714<br>RRID: AB_395000 |  |
| APC anti-mouse F4/80 (clone BM8) | BioLegend | Cat# 123116<br>RRID: AB_893481 |  |
| FITC anti-mouse Ly6G and Ly6C (clone RB6-8C5) | BD Biosciences | Cat# 553127<br>RRID: AB_394643 |  |
| APC/Cyanine7 anti-mouse IgD (clone 11-26c.2a) | BioLegend | Cat# 405716<br>RRID: AB_10662544 |  |
| PerCP/Cyanine5.5 anti-mouse IgD (clone 11-26c.2a) | BioLegend | Cat# 405710<br>RRID: AB_1575113 |  |
| APC anti-mouse IgG1 (clone X56) | BD Biosciences | Cat# 550874<br>RRID: AB_398470 |  |
| PE/Cyanine7 anti-mouse IgM (clone R6-60.2) | BD Biosciences | Cat# 552867<br>RRID: AB_394500 |  |
| FITC anti-mouse Ly-6C (clone AL-21) | BD Biosciences | Cat# 553104<br>RRID: AB_394628 |  |
| PE/Cyanine7 anti-mouse Ly-6C (clone AL-21) | BD Biosciences | Cat# 560593<br>RRID: AB_1727557 |  |
| PerCP/Cyanine5.5 anti-mouse Ly6G (clone 1A8) | BD Biosciences | Cat# 560602<br>RRID: AB_1727563 |  |
| PE anti-mouse I-A/I-E (clone M5/114.15.2) | BioLegend | Cat# 107608<br>RRID: AB_313323 |  |
| FITC anti-mouse NK-1.1 (clone PK136) | BioLegend | Cat# 108706<br>RRID: AB_313393 |  |
| PE/Cyanine7 anti-mouse NK-1.1 (clone PK136) | BioLegend | Cat# 108714<br>RRID: AB_389364 |  |
| PE/Cyanine7 anti-mouse Sca-1 (clone E13-161.7) | BioLegend | Cat# 122514<br>RRID: AB_756199 |  |
| APC/Cyanine7 anti-mouse Siglec F (clone E50-2440) | BD Biosciences | Cat# 565527<br>RRID: AB_2732831 |  |
| FITC anti-mouse TCRgd (clone GL3) | Invitrogen | Cat# 11-5711-82<br>RRID: AB_465238 |  |
| PE/Cyanine7 anti-mouse TCRgd (clone GL3) | Invitrogen | Cat# 25-5711-82<br>RRID: AB_2573464 |  |
| Ulex Europaeus Agglutinin I (UEA I), Fluorescein | Vector Laboratories | Cat# FL-1061-2<br>RRID: AB_2336767 |  |
| LIVE/DEAD<sup>TM</sup> Fixable aqua dead cell stain kit | Thermo Fisher Scientific | Cat#L34966 |  |
| LEGENDplex™ Mouse Immunoglobulin Isotyping Panel (6-plex) with V-bottom Plate | BioLegend | Cat# 740493 |  |
| Anti-WNK1 | R&D System | Cat# AF2849<br>RRID: AB_2241735 |  |
| Anti-WNK1 pT60 | Cell Signaling | Cat# 4946S<br>RRID: AB_2304531 |  |
| Anti-OSR1 | Protein Tech. | Cat# 15611-1-AP<br>RRID: AB_2299030 |  |
| Anti-OSR1 pT185 | Abnova | Cat# PAB29214 |  |
| Chemicals, Peptides, and Recombinant Proteins |  |  |  |
| Recombinant murine CXCL13 | PeproTech | Cat# 250-24 |  |
| Recombinant Mouse IL-7 | PeproTech | Cat# 796-IC-050 |  |
| Fixation Buffer | BioLegend | Cat# 217-17 |  |
| Intracellular Staining Permeabilization Wash Buffer (10x) | BioLegend | Cat# 420801 |  |
| Bovine Serum albumin fatty acid free (low endotoxin) | Sigma-Aldrich | Cat# 421002 |  |
| 2,2,2-Tribromoethanol (Avertin) | Sigma-Aldrich | Cat# 8806 |  |
| 2-methyl-2-butanol | Sigma-Aldrich | Cat# T48402-5G |  |
| WNK463 | Cayman Chemical | Cat# A20173 |  |
| WNK-IN-11 | Cayman Chemical | Cat# 37673 |  |
| D-Sorbitol | Sigma-Aldrich | Cat# 29676 |  |
| Metolazone | Sigma-Aldrich | Cat# 14630 |  |
| 1-Bromo-3-chloropropane | Sigma-Aldrich | Cat# M1196-5MG |  |
| AllPrep DNA/RNA Kits | Qiagen | Cat# B9673-200ML |  |
| RNase-Free DNase Set | Qiagen | Cat# 80204 |  |
| Agilent RNA 6000 Pico Kit | Agilent Technologies | Cat# 79254 |  |
| Quant-it™ RiboGreen RNA Assay Kit | Thermo Fisher Scientific | Cat# 5067-1513 |  |
| Illumina® Stranded mRNA Prep, Ligation (96 samples) | illumina | Cat# R11490 |  |
| KAPA SYBR FAST qPCR Kits | Roche Diagnostics | Cat# 20040534 |  |
| Software and Algorithms |  |  |  |
| OpenOmics RNA-seek | OpenOmics | https://github.com/OpenOmics/RNA-seek |  |
| FlowJo v10.8.x | Tree Star | https://www.flowjo.com/ |  |
| ImageJ 1.53a | NIH | https://imagej.nih.gov/ij/ |  |
| Imaris v10.0.1 | Oxford Instruments | http://www.bitplane.com/imaris |  |
| Prism v9.3.1 | GraphPad | https://www.graphpad.com/scientific-software/prism/ |  |
| Adobe Photoshop | Adobe | https://www.adobe.com |  |
| DESeq2 | Bioconductor | https://bioconductor.org |  |
| FLOW CYTOMETERS |  |  |  |
| FACSCelesta™ SORP | Laser lines | Emission filters (nm) | Fluorochrome |
|  | 488 nm | 530/30 | FITC |
|  |  | 710/50 | PerCP Cy5.5 |
|  | 561 nm | 586/15 | PE |
|  |  | 610/20 | PE CF594 |
|  |  | 670/30 | PE-Cy5 |
|  |  | 780/60 | PE-Cy7 |
|  | 640 nm | 660/20 | APC |
|  |  | 730/45 | Alexa Fluor 700, APC 700 |
|  |  | 780/60 | APC Cy7, LIVE/DEAD Fixable Near-IR stain |
|  | 405 nm | 450/50 | pacific Blue, BV-421, Horizon V450, eFluor 450 |
|  |  | 525/50 | LIVE/Dead Fixable Aqua stain |
|  |  | 610/20 | BV605, LIVE/Dead Fixable Yellow stain |
|  |  | 670/30 | BV650 |
|  |  | 710/50 | BV711 |
|  |  | 780/60 | BV786 |
| FACSymphony A3 | Laser lines | Emission filters (nm) | Fluorochrome |
|  | 355 nm | 820/60 | BUV805 |
|  |  | 740/35 | BUV737 |
|  |  | 670/30 | BUV661, Hoechst Red |
|  |  | 610/20 | BUV615 |
|  |  | 586/15 | BUV563 |
|  |  | 450/50 | LIVE/DEAD™ Fixable Blue stain, BUV496, DAPI, Hoechst Blue |
|  |  | 379/28 | BUV395 |
|  | 488 nm | 515/20 | FITC, Alexa Fluor 488, BB515 |
|  |  | 610/20 | BB630 |
|  |  | 710/50 | PerCP Cy5.5 |
|  |  | 780/60 | BB790 |
|  | 561 nm | 586/15 | PE |
|  |  | 610/20 | PE CF594 |
|  |  | 670/30 | PE-Cy5 |
|  |  | 780/60 | PE-Cy7 |
|  | 640 nm | 670/30 | APC |
|  |  | 710/50 | Alexa Fluor 700, APC 700 |
|  |  | 780/60 | APC Cy7, LIVE/DEAD Fixable Near-IR stain |
|  | 405 nm | 431/28 | Pacific Blue, BV-421, Horizon V450, eFluor 450 |
|  |  | 470/15 | LIVE/Dead Fixable Aqua stain |
|  |  | 610/20 | BV605, LIVE/Dead Fixable Yellow stain |
|  |  | 670/30 | BV650 |
|  |  | 710/50 | BV711 |
|  |  | 780/60 | BV786 |

## Experimental Model

C57BL/6 (MGI:2159736, IMSR_JAX:000664) mice were obtained from the Jackson Laboratory. The C57/BL6 mb1-Cre mice were kindly provided by Dr. M. Reth and were bred with the Wnk1^fl/fl^ mice to generate the *Wnk1*^fl/fl^mb1-Cre mice. All mice used in this study were 6–24 weeks of age. Mice were housed under specific pathogen–free conditions. All the animal experiments and protocols used in the study were approved by the National Institute of Allergy and Infectious Diseases’ Animal Care and Use Committee at the National Institutes of Health. Ethical approval number is LIRID 15.

## Methods Details

### Generation of *Wnk1*^fl/fl^ mice

Heterozygous Wnk1-flox mice were obtained from Cyagen Biosciences (Santa Clara, CA) and intercrossed to generate homozygous *Wnk1*^fl/fl^ mice. The mouse *Wnk1* gene (NCBI Reference Sequence: NM_001199084; Ensembl: ENSMUSG00000045962) is located on chromosome 6 and contains 28 exons, with the ATG start codon in exon 1 and the TAG stop codon in exon 28 (transcript ENSMUST00000088644). Exon 2 was selected as the conditional knockout (cKO) region. Deletion of exon 2 results in a frameshift and loss of WNK1 function. The expected size of the effective cKO region is approximately 2,533 bp. The conditional allele was generated by Cyagen as follows: homologous arms and the cKO region were generated by PCR using BAC clone RP23-113F15 as the template. Cas9, gRNA, and the targeting vector were co-injected into fertilized eggs. Founder mice were genotyped by PCR followed by sequencing to confirm correct targeting. Homozygous *Wnk1^fl/fl^* mice were subsequently bred with *mb1-Cre* mice to generate the experimental genotypes used in this study.

### Cells

Spleens, LNs, and PPs were removed and gently dissociated into single-cell suspensions. Bone marrow cells were collected by flushing isolated femurs with PBS. Peripheral blood samples were collected by mandibular vein bleeding. After removing RBCs with Tris–NH_4_Cl, the cells were resuspended in PBS containing 1% BSA at 4°C. B cells were isolated by negative depletion using biotinylated Abs to CD4, CD8, CD3, CD117, CD11b, CD11c, Gr-1 (Ly-6C and Ly-6G), and TCRγδ, NK1.1 and Dynabeads M-280 Streptavidin (Thermo Fisher Scientific). The B cell purities were >95%. When needed splenic B cells were cultured in RPMI 1640 containing 10% heat-inactivated fetal calf serum, 2 mM L-glutamine, antibiotics (100 IU/ml penicillin and 100 μg/ml streptomycin), 1 mM sodium pyruvate, and 50 μM 2-ME.

### Flow cytometry

Single cells were resuspended in PBS, 2% FCS, and stained with fluorochrome-conjugated or biotinylated Abs against B220 (RA3-6B2), CD19 (1D3), CD23 (B3B4), CD21/35 (4E3), CD93 (AA4.1), CD43 (S7), IgD (11-26c-2a), IgM (R6-60.2), CD24 (M1/69), BP-1 (6C3), CD3 (145-2C11), CD4 (GK1.5 or RM4-5), CD5 (53-7.3)CD8 (53-6.7), CD11c (HL3 or N418), CD11b (M1/70), CD62L (MEL-16), NK1.1 (PK136), TCRγδ (GL3), I-A/I-E (M5/114.15.2), Nk1.1 (PK136), Sca-1 (E13-161.7), Siglec F (E50-2440), F4/80 (BM8), CD138 (281-2), CD45 (30-F11), Ly-6G (1A8), and Ly-6C (AL-21). A LIVE/DEAD Fixable Aqua Dead Cell Stain Kit was used in all experiments to exclude dead cells. Compensation was performed using CompBeads and ArC Amine Reactive Compensation Beads individually stained with each fluorochrome. Compensation matrices were calculated with FACSDiva software. Data acquisition was done on FACSCelesta™ SORP or FACSymphony A3 flow cytometer and analyzed with FlowJo software version 10.10.0.

### Bone marrow B cell development and EdU incorporation assay

Bone marrow cells were isolated from two femurs and two tibias from each mouse and prepared as single-cell suspensions. Bone marrow samples from individual mice were processed and cultured separately. Red blood cells were lysed with 1× RBC lysis buffer, and cells were counted. Bone marrow cells (1 × 10^6^ cells) were cultured in 1 ml of complete RPMI medium per well in 48-well plates. After 1 h, recombinant IL-7 was added to a final concentration of 10 ng/mL. Cells were cultured in the presence of IL-7 alone or IL-7 together with WNK463 (5 µM), WNK-IN-11 (5 µM), or metolazone (1, 5, or 10 µM). IL-7 and the respective inhibitors were replenished every 2 days during the 7-day culture period. Bone marrow cells were analyzed on days 0, 2, and 7. For EdU incorporation analysis, EdU was added to day 2 and day 7 cultures at a 1:1,000 dilution 90 min before harvest. Cells were harvested and stained for surface markers, and a LIVE/DEAD Fixable Aqua Dead Cell Stain Kit was used to exclude dead cells. Following surface staining and fixation, incorporated EdU was detected using the Click-iT EdU Alexa Fluor 488 Flow Cytometry Assay Kit (Thermo Fisher Scientific) according to the manufacturer’s instructions. Day 0 samples were processed using the same staining and Click-iT detection procedure, including the Alexa Fluor 488 azide reaction, but were not exposed to EdU and were used as negative controls to establish the EdU-positive gate. Compensation was performed using CompBeads and ArC Amine Reactive Compensation Beads individually stained with each fluorochrome. Compensation matrices were calculated using FACSDiva software. Data were acquired on a FACSCelesta SORP or FACSymphony A3 flow cytometer and analyzed using FlowJo software (version 10.10.0).

### Immunoblotting

Splenic B cells were lysed in RIPA buffer with 1 mM NaF, 1 mM PMSF, 1 mM DTT, and 1 mM Na_3_VO_4_ with cOmplete protease inhibitor cocktail and PhosStop phosphatase inhibitor tablets. Cell lysates were separated by SDS-PAGE and transferred to nitrocellulose membranes by the iBLOT gel transfer system. Membranes were incubated with 5% nonfat milk (w/v) in TBS buffer (25 mM Tris-HCl [pH 7.5], 150 mM NaCl, 0.1% Tween 20) for 1 h and incubated with the primary antibody in TBS buffer with 2.5% nonfat milk or 5% BSA (w/v) overnight by shaking at 4°C. The appropriate second antibodies conjugated to HRP were used to detect the protein of interest with enhanced chemiluminescence (ECL). Primary and secondary antibodies used, their source, and dilutions are in Resource Table.

### Serum Antibody Measurements

Mouse serum immunoglobulin levels were measured using the LEGENDplex™ Mouse Immunoglobulin Isotyping Panel (6-plex) for IgG1, IgG2b, IgG2c, IgG3, IgA, and IgM, and the LEGENDplex™ Mouse IgE Assay for IgE, which was analyzed separately. Blood samples were collected and allowed to clot for at least 30 min at room temperature, centrifuged at 1,000 × g for 20 min, and serum aliquots were stored at −80°C until use. Beads, detection antibodies, and streptavidin-PE were added to each sample and standard according to the manufacturer’s instructions, followed by incubation on a shaker (∼800 rpm) at room temperature in the dark. Samples were washed and analyzed by flow cytometry, and data were processed using LEGENDplex™ Data Analysis Software.

### Immunohistochemistry

Immunohistochemistry was performed using a modified method of a previously published protocol[41]. Briefly, freshly isolated LNs, thymuses, Peyer’s Patches, or spleens were fixed in newly prepared 4% PFA overnight at 4°C on an agitation stage. Lymphoid organs were embedded in 4% low melting point agarose in PBS and sectioned with a vibratome at a thickness of 30 μm. Thick sections were blocked in PBS containing 10% fetal calf serum, anti-Fcγ receptor (1 mg/ml), and 0.1% Triton X-100 for 30 min at room temperature. Sections were stained overnight at 4°C on an agitation stage with the indicated antibodies, which included B220 (RA3-6B2) and CD138 (281-2). The lectin UEA-I (Ulex europaeus agglutinin) was used to stain thymuses. Stained thick sections were analyzed using a Leica SP8 confocal microscope equipped with an HC PL APO CS2 40× (NA, 1.30) oil objective and images were processed with Leica LAS AF software and Imaris software 11.0.0.

### RNA preparation

Purified splenic B cells were cultured in complete RPMI medium. For the WNK463/CXCL13 experiment, cells were rested for 30 min and then treated with either 5 μM WNK463 or DMSO as vehicle control. After 1 h, 1 μg/mL CXCL13 or PBS was added, and cells were incubated for an additional 3 h before harvest. This resulted in four experimental groups: DMSO/PBS control, DMSO/CXCL13, WNK463/PBS, and WNK463/CXCL13, with six biological replicates initially generated per group. Principal component analysis (PCA) of variance-stabilizing transformed (VST) count data identified one WNK463/PBS sample (mouse 3) as a clear outlier from the remaining WNK463/PBS samples; this sample was excluded from downstream differential-expression analysis, resulting in five biological replicates for the WNK463/PBS group. For the WNK-IN-11/sorbitol experiment, cells were rested for 30 min and then treated for 4 h with DMSO as vehicle control, 5 μM WNK-IN-11, or 0.1 M sorbitol (n = 6 biological replicates per group). Each sample contained 3 × 10^6^ B cells. Following treatment, cells were collected by centrifugation, lysed in 1 mL TRIzol (Thermo Fisher Scientific), and stored at −80°C until RNA extraction. For RNA extraction, 800 μL of each cell lysate was combined with 200 μL TRIzol and 200 μL 1-bromo-3-chloropropane, mixed, and centrifuged at 16,000 × *g* for 15 min at 4°C. The RNA-containing aqueous phase was combined with 600 μL RLT lysis buffer containing 1% β-mercaptoethanol, and total RNA was extracted using the Qiagen AllPrep DNA/RNA Kit with an additional on-column DNase I treatment. RNA integrity was assessed using an Agilent 2100 Bioanalyzer with the RNA 6000 Pico Kit. RNA yield was determined using the Quant-iT RiboGreen RNA Assay on a Tecan Spark multimode microplate reader.

### RNA sequencing and differential expression analysis

Stranded mRNA sequencing libraries were prepared using the Illumina Stranded mRNA Prep, Ligation kit according to the manufacturer’s instructions. For the WNK463/CXCL13 experiment, libraries were prepared from 25 ng total RNA and amplified for 15 PCR cycles. For the WNK-IN-11/sorbitol experiment, libraries were prepared from 225 ng total RNA and amplified for 13 PCR cycles. Final libraries were assessed using Agilent BioAnalyzer DNA 1000 chips and quantified using the KAPA SYBR FAST Universal qPCR Kit for Illumina sequencing. Libraries were normalized to 4 nM, pooled, denatured, and diluted to 1.8 pM for clustering. Paired-end sequencing (2 × 74 cycles) was performed on an Illumina NextSeq 550 using High Output flow cells. FASTQ read preprocessing, quality assessment, and alignment to the mouse genome (mm39, annotation version M31) were performed using the OpenOmics RNA-seek pipeline. Prior to differential expression analysis, genes were retained if they had at least 10 counts in at least five samples. Differential gene expression was analyzed using DESeq2.

### RNA-seq differential expression and pathway analysis

For the CXCL13/WNK463 experiment, differential expressions were analyzed using a factorial model containing main effects for CXCL13 and WNK463 and a CXCL13:WNK463 interaction term. The interaction term was used to identify genes for which the response to combined CXCL13 and WNK463 treatment differed from that predicted by the individual treatment effects. Interaction genes were considered significant at adjusted p < 0.05 and |log₂ fold change| ≥ 1. For heatmaps, expression values were log₂-transformed and row-normalized by Z-score; where indicated, biological replicates were averaged within treatment groups for visualization. Preranked gene set enrichment analysis (GSEA) was performed using mouse MSigDB 2025.1 gene sets, including curated (M2) and Gene Ontology (M5) collections. Genes were ranked by the relevant differential-expression or interaction coefficient. Gene sets were restricted to those containing 15–500 represented genes, and permutation-based enrichment was used to calculate normalized enrichment scores (NES) and multiple-testing-adjusted *q* values. To interpret differential gene expressions at the pathway level, targeted gene-set overlap analysis was also performed. WNK inhibitor- and sorbitol-responsive gene subsets (FDR < 0.05), separated according to the sign of the log₂ fold change, were intersected with curated functional modules representing hypertonic stress/UPR/oxidative stress, cell cycle/DNA replication, translation/ribosome biogenesis, mitochondrial/OXPHOS, actin cytoskeleton/migration, and NF-κB/immune regulation. Overlapping genes were reported for each module. Where indicated, Fisher’s exact tests were used to evaluate overrepresentation relative to the expressed-gene universe, followed by Benjamini–Hochberg correction for multiple testing.

### Quantification and statistical analyses

Statistical procedures for RNA-seq differential expression, interaction analyses, and gene-set analyses are described above. For non-transcriptomic experiments, individual mice or independent cultures were treated as biological replicates. Data are presented as mean ± SEM unless otherwise indicated. Comparisons between two groups were performed using unpaired two-tailed Student’s *t* tests. Comparisons involving multiple groups or repeated measurements were performed using analysis of variance (ANOVA), as appropriate. In vivo experiments included 3–10 mice per experimental group. Statistical analyses were performed using GraphPad Prism, and p < 0.05 was considered statistically significant unless otherwise indicated. Statistical significance is denoted as *p < 0.05, **p < 0.005, and ***p < 0.0005.

## Supplement

PDF (1.76 MB)

Document S1. Figures S1-S4.

Spreadsheet (17 KB)

Data S1. Wnk pathway expression table and modules in B cells, related to Figure 1.

Spreadsheet (5.6 MB)

Data S2. CXCL13 and WNK463 stimulated B cells FPKM, related to Figure 5.

Spreadsheet (8.6 MB)

Data S3. WNK-IN-11 and Sorbitol stimulated B cells FPKM, related to Figure 5.

PDF file (2.6 MB)

Data S4. Heatmaps, PCA plots, volcano plots, and correlation matrix from RNA sequencing data, related to Figure 5.

Spreadsheet (25 KB)

Data S5. Comparison WNK463 and WNK-IN-11 treatment of B cells, DEGs, top concordant and discordant DEGs, Hallmark pathways, and shared NF-κB target genes, related to Figure 5.

Spreadsheet (32 KB)

Data S6. GSEA Cxcl13 treated versus control B cells, related to Figure 5.

Spreadsheet (1.2 MB)

Data S7. CXCL13-WNK463 interaction: DEGs and Hallmark pathways, related to Figure 5.

Spreadsheet (57 kb)

Data S8. Comparison Sorbitol versus WNK-IN-11 treated B cells: DEGs and Hallmark pathways, related to Figure 6.

Spreadsheet (300 KB)

Data S9. Comparison Sorbitol versus WNK463 treated B cells: DEGs and Hallmark pathways, related to Figure 7.

Spreadsheet (81 KB)

Data S10. Overlap of Sorbitol, WNK463, and WNK-IN-11: DEGs, Hallmark pathways, and transporters, related to Figure 7.

