## Supplementary material for "WNK1 Stabilizes B Cell Signaling Thresholds by Coupling Ion Homeostasis to Antigen Receptor and Chemokine Networks": Figure S1-S4


#### Contents


Figure S1. Expression and co-expression of WNK pathway components across B-cell populations, related to Figure 1.

Figure S2. Residual B cells from Wnk1 conditional knockout mice show Cre-mediated deletion of Wnk1 exon 2, related to Figure 2.

Figure S3. WNK kinase inhibition selectively modifies CXCL13-induced transcriptional programs in B cells, related to Figure 5.

Figure S4. WNK kinase inhibition alters transcriptional programs associated with glycolysis, lactylation, and B-cell differentiation, related to Figure 5.

### Figure S1.

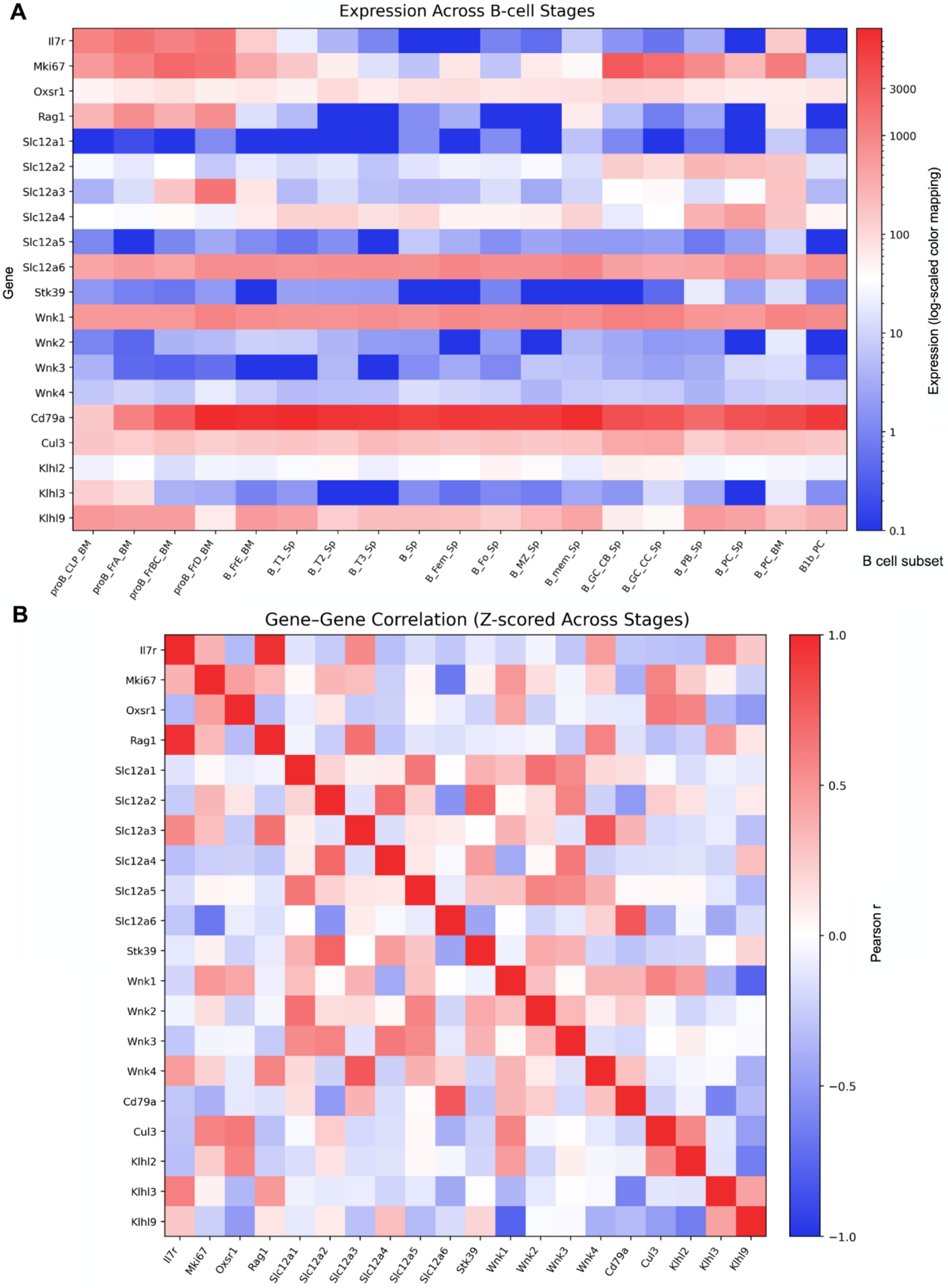

A
Expression Across B-cell Stages
Gene
Il7r
Mki67
Oxsr1
Rag1
Slc12a1
Slc12a2
Slc12a3
Slc12a4
Slc12a5
Slc12a6
Stk39
Wnk1
Wnk2
Wnk3
Wnk4
Cd79a
Cul3
Klhl2
Klhl3
Klhl9
proB_CLP_BM
proB_FrA_BM
proB_FrBC_BM
proB_FrD_BM
B_FrE_BM
B_T1_Sp
B_T2_Sp
B_T3_Sp
B_Sp
B_Fem_Sp
B_Fo_Sp
B_MZ_Sp
B_mem_Sp
B_GC_CB_Sp
B_GC_CC_Sp
B_PB_Sp
B_PC_Sp
B_PC_BM
B1b_PC
B cell subset
3000
1000
100
10
1
0.1
Expression (log-scaled color mapping)
B
Gene–Gene Correlation (Z-scored Across Stages)
Il7r
Mki67
Oxsr1
Rag1
Slc12a1
Slc12a2
Slc12a3
Slc12a4
Slc12a5
Slc12a6
Stk39
Wnk1
Wnk2
Wnk3
Wnk4
Cd79a
Cul3
Klhl2
Klhl3
Klhl9
Il7r
Mki67
Oxsr1
Rag1
Slc12a1
Slc12a2
Slc12a3
Slc12a4
Slc12a5
Slc12a6
Stk39
Wnk1
Wnk2
Wnk3
Wnk4
Cd79a
Cul3
Klhl2
Klhl3
Klhl9
1.0
0.5
0.0
−0.5
−1.0
Pearson r

**Figure S1. Expression and co-expression of WNK pathway components across B-cell populations, related to Figure 1.**

(A) Heatmap showing mRNA expression levels of WNK pathway components, SLC12 family ion transporters, and selected developmental/proliferative genes across developing and mature B-cell populations. Expression values are displayed on a logarithmic color scale to accommodate differences in expression magnitude among genes. The heatmap demonstrates stage- and population-dependent variation in components of the WNK–ion transport network. Expression values are displayed using a logarithmically scaled color map to visualize differences in absolute expression magnitude among genes; values were not row-normalized for this panel.

(B) Gene–gene correlation across B-cell populations. Gene–gene correlation heatmap showing pairwise Pearson correlation coefficients among WNK pathway components, SLC12 family transporters, and selected developmental/proliferative genes. Gene expression was standardized by Z-score across B-cell populations before correlation analysis. Positive correlations identify genes with similar expression patterns across developmental stages and mature B-cell subsets, whereas negative correlations indicate opposing expression patterns.

### Figure S2.

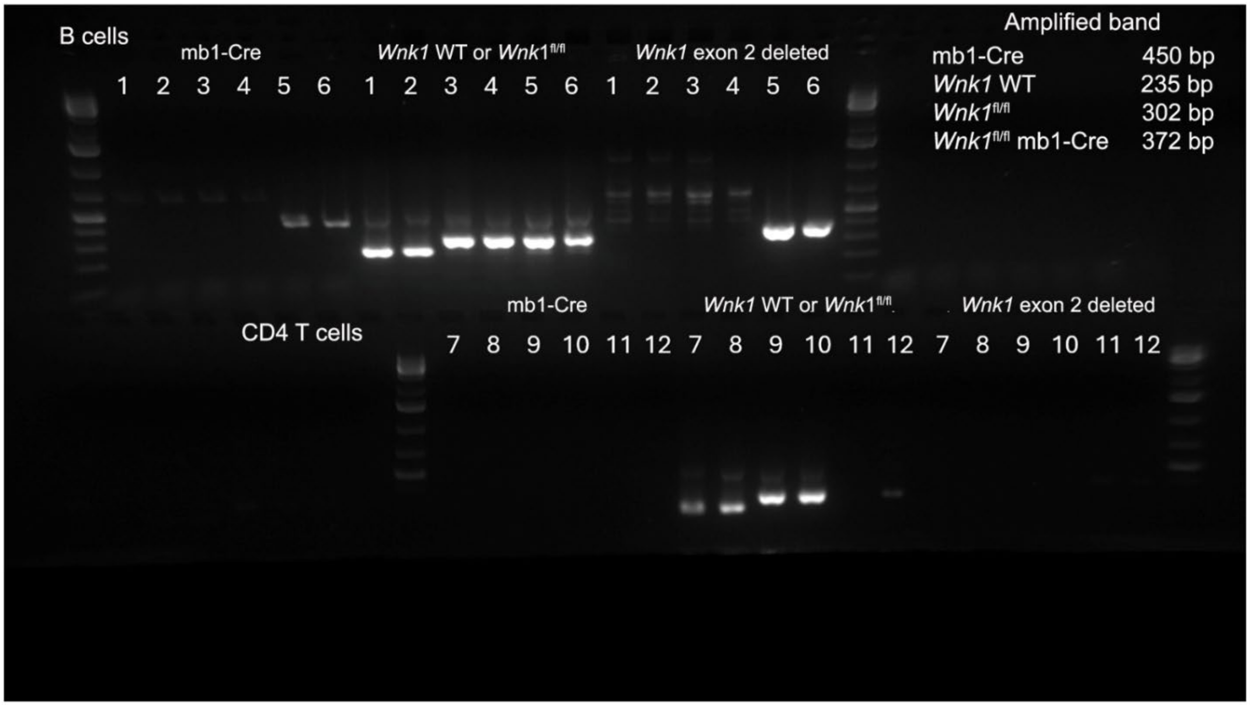


Lanes

1, 2 : C57/BL6 WT mouse B cells
3, 4 : Wnk1$^{fl/fl}$ mouse B cells
5, 6 : Wnk1$^{fl/fl}$ mb1-Cre mouse B cells

7, 8 : C57/BL6 WT mouse CD4 T cells
9, 10 : Wnk1$^{fl/fl}$ mouse CD4 T cells
11, 12 : Wnk1$^{fl/fl}$ mb1-Cre mouse CD4 T cells

**Figure S2. Residual B cells from Wnk1 conditional knockout mice show Cre-mediated deletion of Wnk1 exon 2, related to Figure 2.**

DNA was isolated from sorted B cells (top) and sorted CD4 T cells (bottom) from the same mice. The samples were obtained from two C57BL/6 wild-type mice, two *Wnk1*$^{fl/fl}$ mice, and two *Wnk1*$^{fl/fl}$ mb1-Cre mice, as indicated. The DNA samples were analyzed using primer sets detecting mb1-Cre, the intact *Wnk1* gene, and the exon 2-deleted *Wnk1* gene. Residual B cells isolated from *Wnk1*$^{fl/fl}$ mb1-Cre mice contained the exon 2-deleted allele, confirming that these cells had undergone Cre-mediated deletion. In contrast, CD4 T cells isolated from the same mice retained the intact *Wnk1* gene.

### Figure S3.

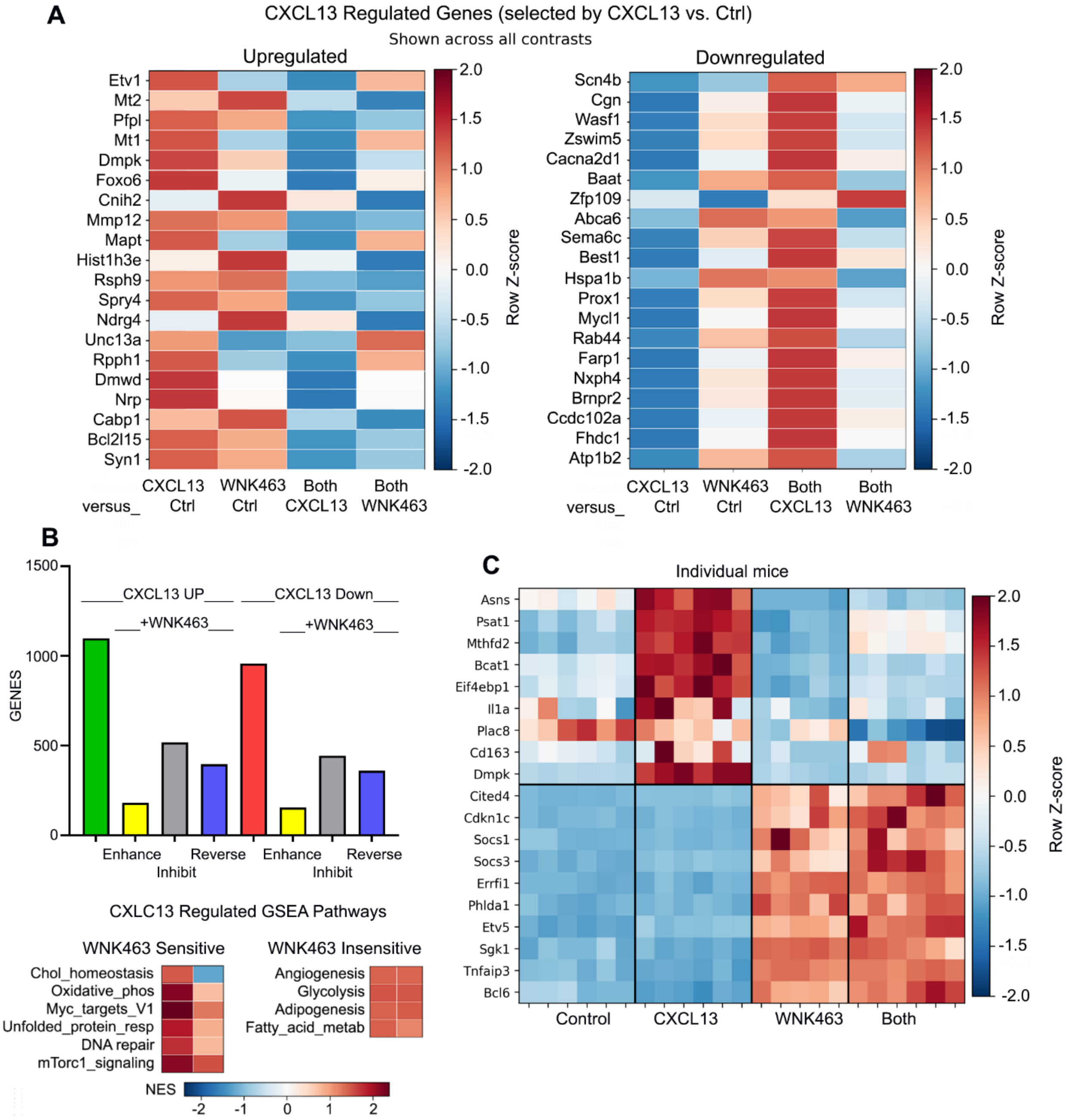


**Figure S3. WNK kinase inhibition selectively modifies CXCL13-induced transcriptional programs in B cells, related to Figure 5.**

Purified murine splenic B cells were treated with vehicle control, CXCL13 (1 µg/mL), WNK463 (5 µM), or WNK463 plus CXCL13 and analyzed by RNA sequencing as described in STAR Methods.

(A) Heatmaps showing the most significantly upregulated or downregulated protein-coding genes following CXCL13 treatment versus control. Differentially expressed genes were identified using DESeq2 (adjusted $p < 0.05$), non-coding RNAs were excluded, and genes were ranked by ascending adjusted *P* value. FPKM values were averaged within treatment groups and standardized by row-wise Z-score to visualize relative expression across the indicated treatment conditions.

(B) Classification of CXCL13-regulated genes according to the effect of WNK463. CXCL13-induced and CXCL13-repressed genes were classified as enhanced, inhibited, or reversed by WNK463 treatment. Lower panels show representative CXCL13-regulated Hallmark gene sets classified as WNK463-sensitive or relatively WNK463-insensitive based on gene set enrichment analysis (GSEA). Color indicates normalized enrichment score (NES).

(C) Heatmap showing expression of selected WNK463-responsive genes across individual biological replicates from control, CXCL13, WNK463, and combined CXCL13 plus WNK463 conditions. FPKM values were standardized independently for each gene across samples by row-wise Z-score, such that colors represent relative rather than absolute expression. Red and blue indicate expression above and below, respectively, the mean expression of each gene across samples. Unsupervised hierarchical clustering was performed on genes and samples. One WNK463-treated sample was excluded from the analysis as an outlier based on principal component analysis.

**Figure S4.**

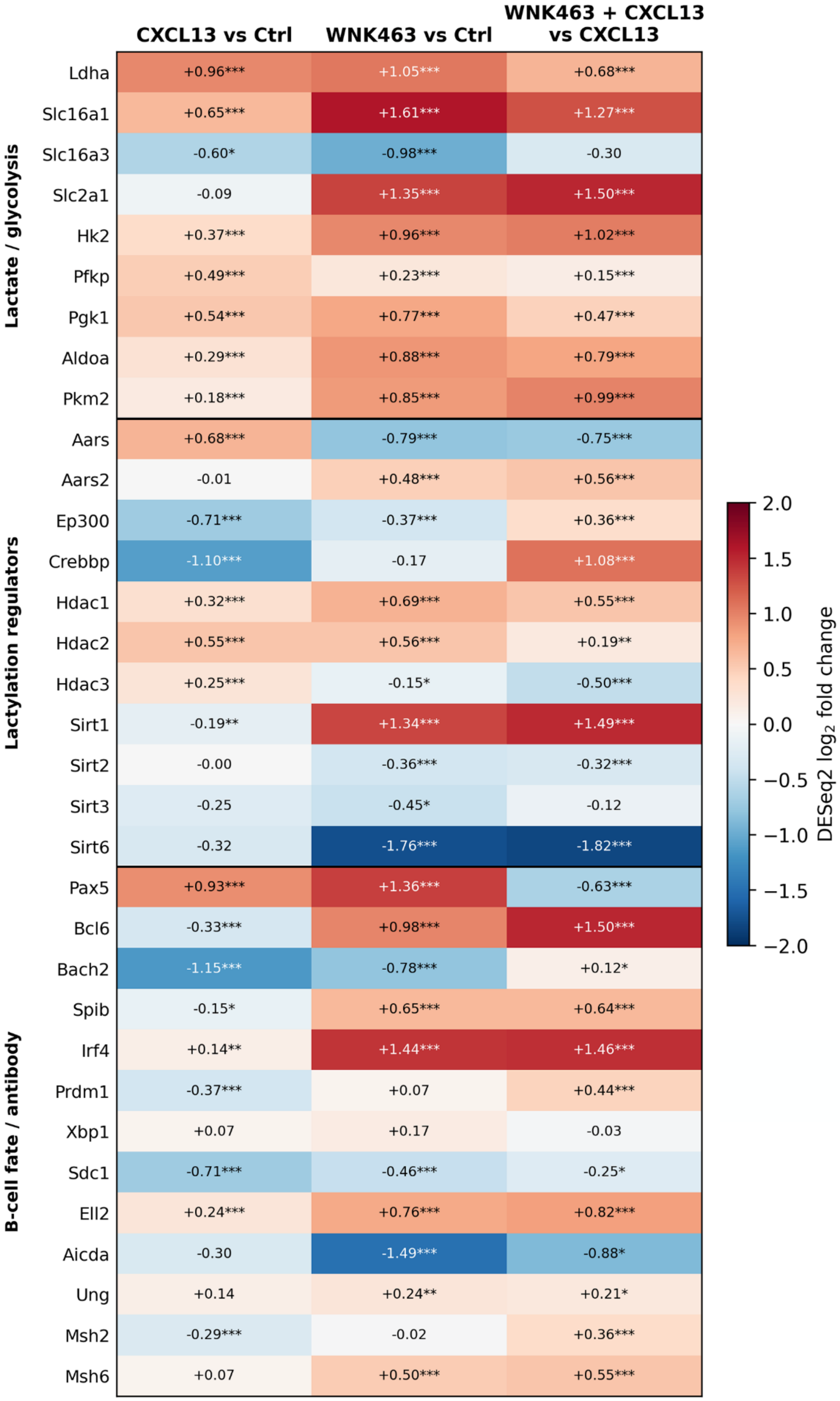

| | | CXCL13 vs Ctrl | WNK463 vs Ctrl | WNK463 + CXCL13 vs CXCL13 |
|---|---|---|---|---|
| **Lactate / glycolysis** | Ldha | +0.96*** | +1.05*** | +0.68*** |
| | Slc16a1 | +0.65*** | +1.61*** | +1.27*** |
| | Slc16a3 | -0.60* | -0.98*** | -0.30 |
| | Slc2a1 | -0.09 | +1.35*** | +1.50*** |
| | Hk2 | +0.37*** | +0.96*** | +1.02*** |
| | Pfkp | +0.49*** | +0.23*** | +0.15*** |
| | Pgk1 | +0.54*** | +0.77*** | +0.47*** |
| | Aldoa | +0.29*** | +0.88*** | +0.79*** |
| | Pkm2 | +0.18*** | +0.85*** | +0.99*** |
| **Lactylation regulators** | Aars | +0.68*** | -0.79*** | -0.75*** |
| | Aars2 | -0.01 | +0.48*** | +0.56*** |
| | Ep300 | -0.71*** | -0.37*** | +0.36*** |
| | Crebbp | -1.10*** | -0.17 | +1.08*** |
| | Hdac1 | +0.32*** | +0.69*** | +0.55*** |
| | Hdac2 | +0.55*** | +0.56*** | +0.19** |
| | Hdac3 | +0.25*** | -0.15* | -0.50*** |
| | Sirt1 | -0.19** | +1.34*** | +1.49*** |
| | Sirt2 | -0.00 | -0.36*** | -0.32*** |
| | Sirt3 | -0.25 | -0.45* | -0.12 |
| | Sirt6 | -0.32 | -1.76*** | -1.82*** |
| **B-cell fate / antibody** | Pax5 | +0.93*** | +1.36*** | -0.63*** |
| | Bcl6 | -0.33*** | +0.98*** | +1.50*** |
| | Bach2 | -1.15*** | -0.78*** | +0.12* |
| | Spib | -0.15* | +0.65*** | +0.64*** |
| | Irf4 | +0.14** | +1.44*** | +1.46*** |
| | Prdm1 | -0.37*** | +0.07 | +0.44*** |
| | Xbp1 | +0.07 | +0.17 | -0.03 |
| | Sdc1 | -0.71*** | -0.46*** | -0.25* |
| | Ell2 | +0.24*** | +0.76*** | +0.82*** |
| | Aicda | -0.30 | -1.49*** | -0.88* |
| | Ung | +0.14 | +0.24** | +0.21* |
| | Msh2 | -0.29*** | -0.02 | +0.36*** |
| | Msh6 | +0.07 | +0.50*** | +0.55*** |

**Figure S4. WNK kinase inhibition alters transcriptional programs associated with glycolysis, lactylation, and B-cell differentiation, related to Figure 5.**

Heatmap showing differential expression of selected genes associated with lactate/glycolytic metabolism, regulators of protein lactylation, and B-cell fate and antibody-secreting cell differentiation following CXCL13 stimulation or WNK463 treatment. Columns show DESeq2 log2 fold changes for CXCL13 versus control, WNK463 versus control, and combined WNK463 plus CXCL13 versus CXCL13. Genes are grouped according to functional category: lactate/glycolysis (top), lactylation regulators (middle), and B-cell fate/antibody-associated genes (bottom). Numbers within cells indicate DESeq2 log2 fold changes, with positive and negative values representing increased and decreased expression, respectively. Color intensity corresponds to the magnitude and direction of the log2 fold change. Asterisks indicate statistical significance after correction for multiple testing (*FDR < 0.05, **FDR < 0.01, ***FDR < 0.001).
